# C/EBPγ-Associated Iron-Stress Dysregulation Links TDP-43 Pathology to Motor Neuron Vulnerability Providing Potential New Insights into Amyotrophic Lateral Sclerosis Pathogenesis

**DOI:** 10.64898/2026.12.01.770603

**Authors:** Rui Jiang, Qinglong Wang, Qiong Li, Douglas Jiang, Jiakai Zhang, Tao Hou, Li Chen, Stavroula Tsitkanou, Keyuan Ren, Lina Jia, Yong-Jie Zhang, Wenyi Wei, Seward B Rutkove, Feng Tian

## Abstract

Amyotrophic lateral sclerosis (ALS) is characterized by selective motor neuron degeneration and cytoplasmic accumulation of TDP-43, yet the cellular stresses contributing to these pathological features remain unclear. Here we identify a link between iron-associated stress and TDP-43 pathology in vulnerable motor neurons. Analysis of human ALS/frontotemporal dementia (FTD) single-nucleus transcriptomic data, combined with single-cell foundation-model approaches, revealed distinct redox and lipid metabolic programmes associated with corticospinal motor neuron vulnerability and identified C/EBPγ as a candidate regulator. In the rNLS8 mouse model of TDP-43 proteinopathy, vulnerable corticospinal motor neurons exhibited reduced expression of the lipid hydroperoxide-detoxifying enzyme GPX4 relative to neighbouring cell populations following doxycycline withdrawal. Pharmacological perturbation of cellular antioxidant defences induced cytoplasmic TDP-43 mislocalization and nuclear-envelope abnormalities in cultured cells, both of which were attenuated by ferrostatin-1. Furthermore, antisense oligonucleotide-mediated suppression of C/EBPγ reduced stress-associated TDP-43 mislocalization in cultured cells and human induced pluripotent stem cell-derived motor neurons. Together, these findings identify lipid peroxidation-associated stress as a potential contributor to TDP-43 pathology and implicate C/EBPγ in modulating neuronal responses to oxidative damage, providing insight into the molecular basis of selective motor neuron vulnerability in ALS.

## Introduction

Amyotrophic lateral sclerosis (ALS) is characterized by the selective degeneration of both corticospinal motor neurons (CSMNs) and spinal motor neurons (SMNs), ultimately leading to paralysis and respiratory failure^1^. Cytoplasmic mislocalization and aggregation of the RNA-binding protein TDP-43 are a pathological hallmark observed in over 95% of ALS cases and approximately 50% of frontotemporal dementia (FTD) cases^2–4^. Yet why TDP-43 pathology emerges preferentially in vulnerable motor neuron populations remains unresolved^5–8^, and the cellular stresses connecting TDP-43 pathology to selective neuronal degeneration are poorly defined. Recent single-nucleus and multi-omic studies have identified shared disease-associated transcriptional changes in vulnerable α motor neurons^9,10^, but how subtype-associated stress programmes intersect with TDP-43 pathology remains unclear.

Motor neuron subtypes differ in their susceptibility to ALS-associated degeneration, raising the possibility that intrinsic stress responses contribute to this selectivity^5–8,11^. Among the cellular stressors implicated in ALS, disrupted iron homeostasis can promote lipid peroxidation and membrane damage^3,12–16^. Given their extensive axonal architecture and metabolic demands, motor neurons may be particularly sensitive to impaired lipid peroxide detoxification. Importantly, lipid peroxidation produced by iron stress does not necessarily imply ferroptotic cell death, leaving as an open question whether iron-associated stress can alter TDP-43 localization before neuronal loss. Nevertheless, these associations have motivated therapeutic strategies aimed at modulating iron metabolism and lipid peroxidation in ALS^11^. In SOD1^G93A^ mice, genetic and pharmacological interventions that limit lipid peroxidation have been shown to improve motor function^3,17–19^. Edaravone, an antioxidant approved for ALS treatment, has been reported to limit lipid oxidation in experimental settings^20,21^. However, whether differences in iron stress and lipid peroxide defence across cell populations contribute to TDP-43 pathology and selective motor neuron vulnerability in ALS remains unclear.

Here, as we describe in detail below, we investigated the relationship between iron-associated stress and TDP-43 pathology by combining a single-cell foundation model. This is a pretrained machine-learning model that captures single cell identities from large-scale sets of transcriptomic data, along with data from rNLS8 mice, HEK293T cells, and human iPSC-derived motor neurons. Separately, we show that computational perturbation of gene programmes in human motor cortex data identifies redox-associated programmes linked to CSMN identity and prioritises C/EBPγ as a candidate regulator. Consistent with these computational findings, we find that C/EBPγ is selectively enriched in CSMNs across human ALS/FTD cortical tissue, supporting its association with subtype-specific stress responses. To further investigate subtype-associated differences in iron stress and lipid peroxide defence, we performed studies to assess glutathione peroxidase 4 (GPX4) expression, a key suppressor of iron-dependent lipid peroxidation^22,23^. We observe a lower proportion of GPX4-positive cells among CTIP2-positive CSMNs than neighbouring CTIP2-negative cells in the rNLS8 motor cortex following doxycycline withdrawal, suggesting considerable heterogeneity in lipid peroxide defence. We then investigate whether pharmacological disruption of antioxidant defences can induce endogenous TDP-43 abnormalities. In HEK293T cells, erastin and RSL3 induce TDP-43 mislocalization and nuclear-envelope abnormalities, both of which are attenuated by ferrostatin-1. Erastin also increases extranuclear TDP-43 in human iPSC-derived motor neurons, whereas C/EBPγ knockdown reduces stress-associated TDP-43 mislocalization in both cellular models. Together, these findings show that disruption of cellular antioxidant defences by itself can induce endogenous TDP-43 mislocalization without introducing mutant TDP-43, and C/EBPγ appears to be a modulator of this stress-associated response.

## Results

### Single-cell foundation model analysis identifies C/EBPγ-associated lipid peroxidation programmes in vulnerable motor neurons in ALS

Single-cell foundation models are computational models trained on large-scale single-cell transcriptomic data to learn patterns of gene expression that distinguish different cell types and states, providing a basis for investigating biological perturbations or mechanisms^24–26^. Selective vulnerability in ALS has been characterized largely by comparisons between gene expression patterns in vulnerable and resistant neurons. We therefore used Universal Cell Embeddings (UCE)^24^, a single-cell foundation model, applied with its pretrained weights held fixed, as a reference that represents a transcriptome through learned gene relationships and asked which cellular programmes are required to maintain CSMN identity, and whether those requirements differ from the requirements of neighbouring excitatory neurons. We analysed 1,061 CSMN nuclei and 1,017 donor-matched non-CSMN layer 5 extratelencephalic nuclei from 44 donors (**Fig. 1a and Extended Data Fig. 1**), including 13 pathologically normal (PN), 15 with sporadic ALS (sALS), and 16 with C9-ALS. This representation separated the two cell classes in every diagnostic group (cross-validated AUC = 1.0). We then withheld the genes of one programme from each nucleus, recomputed its UCE embedding and quantified the resulting shift in its CSMN identity score, repeating this for 2,807 programs and comparing each with random gene sets matched for size and expression. Ranking used the 1,282 programs that were independent of CSMN identity markers.

**Fig. 1.**
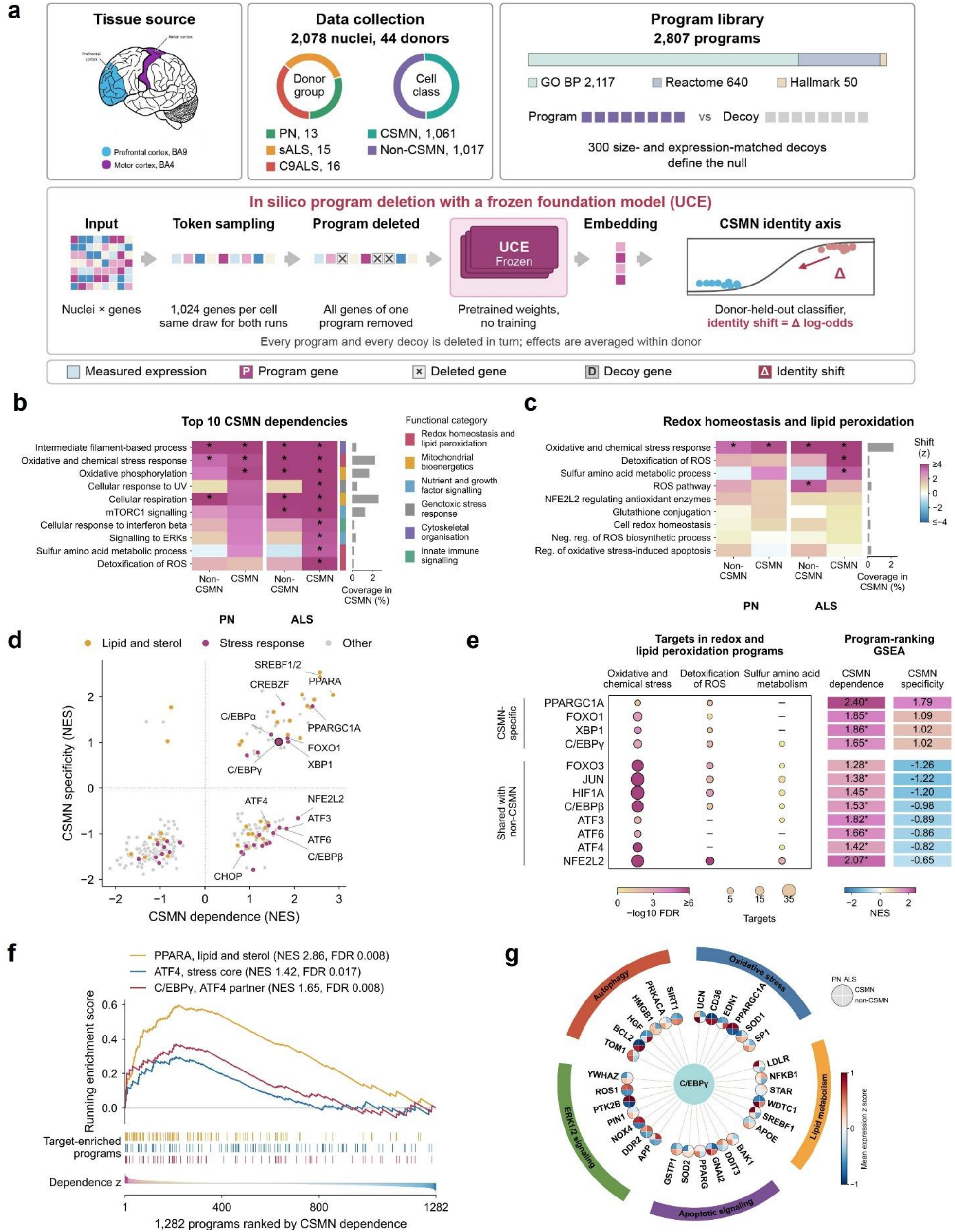
In silico program deletion identifies redox and lipid peroxidation programs on which CSMN identity selectively depends and links them to C/EBPγ. a, Workflow. Nuclei from primary motor cortex (Pineda et al., 2024; 1,061 CSMN and 1,017 donor-matched non-CSMN from 44 donors) are embedded with the frozen UCE model with or without the genes of one program (2,807 programs; 300 size- and expression-matched random sets as null). The identity shift is the change in log-odds on a donor-held-out CSMN classifier. Decoy, random gene set; C9ALS, C9-ALS. b, Top 10 CSMN dependencies among 1,282 marker-filtered programs. Colour, deletion shift z relative to coverage-matched random sets; *FDR < 0.05. Side strip, functional category; bars, CSMN token coverage. The ranking of the 30 highest-ranked programs is shown in Extended Data Fig. 2. CSMN, corticospinal motor neuron; PN, pathologically normal. c, Nine redox and lipid peroxidation programs with distinct gene content. Layout as in b. d, Transcription factors ranked by enrichment of their target programs along CSMN dependence (x) and CSMN specificity (y). Outlined, C/EBPγ. e, Stress-response factors whose targets are enriched in the three programs significant in ALS CSMN. Left, targets per program (dot size, number; colour, −log10 FDR). Right, NES for CSMN dependence (*FDR < 0.05) and specificity. Core integrated-stress-response factors are shared with non-CSMN, whereas C/EBPγ is CSMN-specific. f, Running enrichment along the CSMN dependence ranking for PPARA, ATF4 and its partner C/EBPγ. g, C/EBPγ targets grouped by function; quadrants show mean expression z score in CSMN and non-CSMN of PN and ALS donors. All 31 displayed links are activating in CollecTRI, and edges represent prior links rather than associations inferred here.

Redox and oxidative energy metabolism programmes occupied five of the ten strongest dependencies, with intermediate filament organization and the cellular response to ultraviolet light ranking first and second (**Fig. 1b and Extended Data Fig. 2**). Eleven of the 30 highest-ranked programmes reached FDR < 0.05 in ALS CSMNs, and oxidative energy metabolism recurred throughout that ranking (**Extended Data Fig. 2**). Among nine programmes covering redox state and lipid peroxidation, selected from the library by name and with distinct gene content, three showed significant computational dependence in ALS CSMNs. These were the oxidative and chemical stress response (z = 4.59, FDR = 0.001), detoxification of reactive oxygen species (ROS; z = 4.29, FDR = 0.004) and sulfur amino acid metabolism (z = 3.48, FDR = 0.032). The remaining six, including NFE2L2-regulated antioxidant enzymes and glutathione conjugation, ranked within the random null, placing the dependence on the three redox functions rather than broadly on antioxidant capacity as a whole (**Fig. 1c**). In the same 43 donors with both cell classes, all three programmes showed greater dependence in CSMNs than in non-CSMNs, in 37, 35 and 40 donors respectively, with consistent effects across CSMN subtypes (**Extended Data Figs. 3 and 4a**). The oxidative and chemical stress response and sulfur amino acid metabolism were already CSMN-specific in control donors, suggesting disease-independent differences, whereas ROS detoxification rose further in ALS (sALS and C9-ALS pooled to assess shared disease-associated changes; **Extended Data Fig. 4b**).

We next asked which transcription factors are associated with these programmes, and whether their target sets are themselves CSMN-restricted, regardless of disease status. By ranking 256 factors by enrichment of their targets along the dependence axis, we identified two families, lipid and sterol regulators headed by PPARA (normalized enrichment score or NES = 2.86) and stress-response regulators including NFE2L2, ATF4 and C/EBPγ (**Fig. 1d, f**). Along the CSMN specificity ranking, targets of the core integrated stress response (ATF4, ATF3, ATF6, C/EBPβ and NFE2L2) lay among programmes common to both cell classes (NES -0.98 to -0.65), whereas targets of C/EBPγ (encoded by *CEBPG*), an ATF4 heterodimer partner^27,28^, concentrated on the CSMN-specific side (NES = 1.02, nominal P = 0.035) and were enriched in the oxidative and chemical stress response and in ROS detoxification (**Fig. 1e and Extended Data Fig. 5**). Its CollecTRI^29^ regulon (namely the group of coregulated genes) comprised 91 targets detected in this dataset, 90 of them activating. In donors with at least five nuclei of each cell class (12 PN and 30 ALS), *CEBPG* transcript was higher in CSMNs than in non-CSMNs of ALS donors (dz = 0.61, q = 0.014), with the same direction in PN donors (dz = 0.40, q = 0.43), and *ATF4* lower (dz = -1.92 in control and -1.06 in ALS donors, q < 0.001; **Extended Data Fig. 6a**), and the C/EBPγ target set was differently configured, with lower *BCL2*, *SOD1* and *GSTP1* and higher *PTK2B* and *NOX4* in both PN and ALS donors (28 of 31 targets concordant, Pearson r = 0.94; **Fig. 1g and Extended Data Fig. 6b,c**). CSMNs thus show greater computational dependence on these redox programmes than do neighbouring neurons while expressing lower levels of several C/EBPγ target genes involved in antioxidant defence and anti-apoptotic protection, with similar expression differences between CSMNs and non-CSMNs in both PN and ALS donors.

### C/EBPγ is enriched in vulnerable motor neuron populations in ALS/FTD

Our previous unbiased CRISPR screening and multiomic analyses identified four transcription factors, ATF3, CHOP, ATF4, and C/EBPγ, that regulate two complementary neurodegenerative programmes, with ATF3/CHOP mediating responses to extrinsic stressors and ATF4/C/EBPγ regulating intrinsic neuronal stress responses^28^. To identify potential genetic targets involved in the selective susceptibility of motor neurons in ALS, we analyzed a single nucleus RNA sequencing (snRNA-seq) dataset^30^ of nuclei isolated from the autopsied motor and frontal cortices of *C9orf72*(C9)-ALS, C9-FTD, and control human adult donors (GSE219280^30^). Among these four transcription factors, only C/EBPγ showed differential enrichment in CSMNs compared with non-CSMNs, in both the **C9-ALS** and control groups (**Extended Data Fig. 7a**). As a complementary comparison, we examined their expression in α and γ motor neurons from the intact mouse spinal cord, where α motor neurons are preferentially vulnerable in ALS. This analysis revealed higher *Atf4* expression in γ motor neurons and higher *Ddit3* (CHOP) expression in α motor neurons (GSE161621; **Extended Data Fig. 7b**).

Together, our analyses of the human datasets identify a distinct redox regulatory state in human CSMNs, characterized by a greater dependence on specific oxidative stress-response programmes and a C/EBPγ-associated transcriptional signature. Notably, this state in CSMNs versus other cell types was already evident in control donors, raising the possibility that intrinsic differences in redox regulation may contribute to the selective vulnerability of CSMNs under disease-associated stress.

### C/EBPγ and GPX4 exhibit differential expression in the motor cortex of TDP-43 proteinopathy mice

To determine whether the CSMN-associated redox regulatory features identified in human transcriptomic data are also evident at the protein level *in vivo*, we examined the motor cortex using the rNLS8 mouse model of TDP-43 proteinopathy^31–33^. We compared On DOX controls, comprising wild-type, single-transgenic and double-transgenic rNLS8 mice, with rNLS8 mice following four weeks of doxycycline withdrawal (Off DOX), demonstrating a motor neuron disease phenotype. Given the association of CSMN identity with redox-related stress-response programs, we examined C/EBPγ and GPX4 by immunofluorescence staining alongside CTIP2^34^, a commonly used marker of CSMNs, in layer V of the primary motor cortex (M1). Consistent with our transcriptomic findings, the percentage of C/EBPγ-positive cells was significantly higher among CTIP2-positive cells than among neighboring CTIP2-negative cells in both On DOX controls and four-week Off DOX rNLS8 mice (**Fig. 2a-c**). We next examined GPX4 to assess potential differences in lipid peroxide defence between these cortical cell populations. In On DOX controls, GPX4 positivity was significantly higher in CTIP2-positive CSMNs than in CTIP2-negative non-CSMNs (**Fig. 2d, e**). In four-week Off DOX rNLS8 mice, GPX4 positivity was significantly lower in CTIP2-positive than in CTIP2-negative populations in the M1 cortex (**Fig. 2d, f**). Together, these findings reveal distinct patterns of C/EBPγ expression and GPX4 immunoreactivity across cortical cell populations in a mouse model of TDP-43 proteinopathy, highlighting cell population-associated heterogeneity in stress-response and antioxidant defence pathways.

**Fig. 2.**
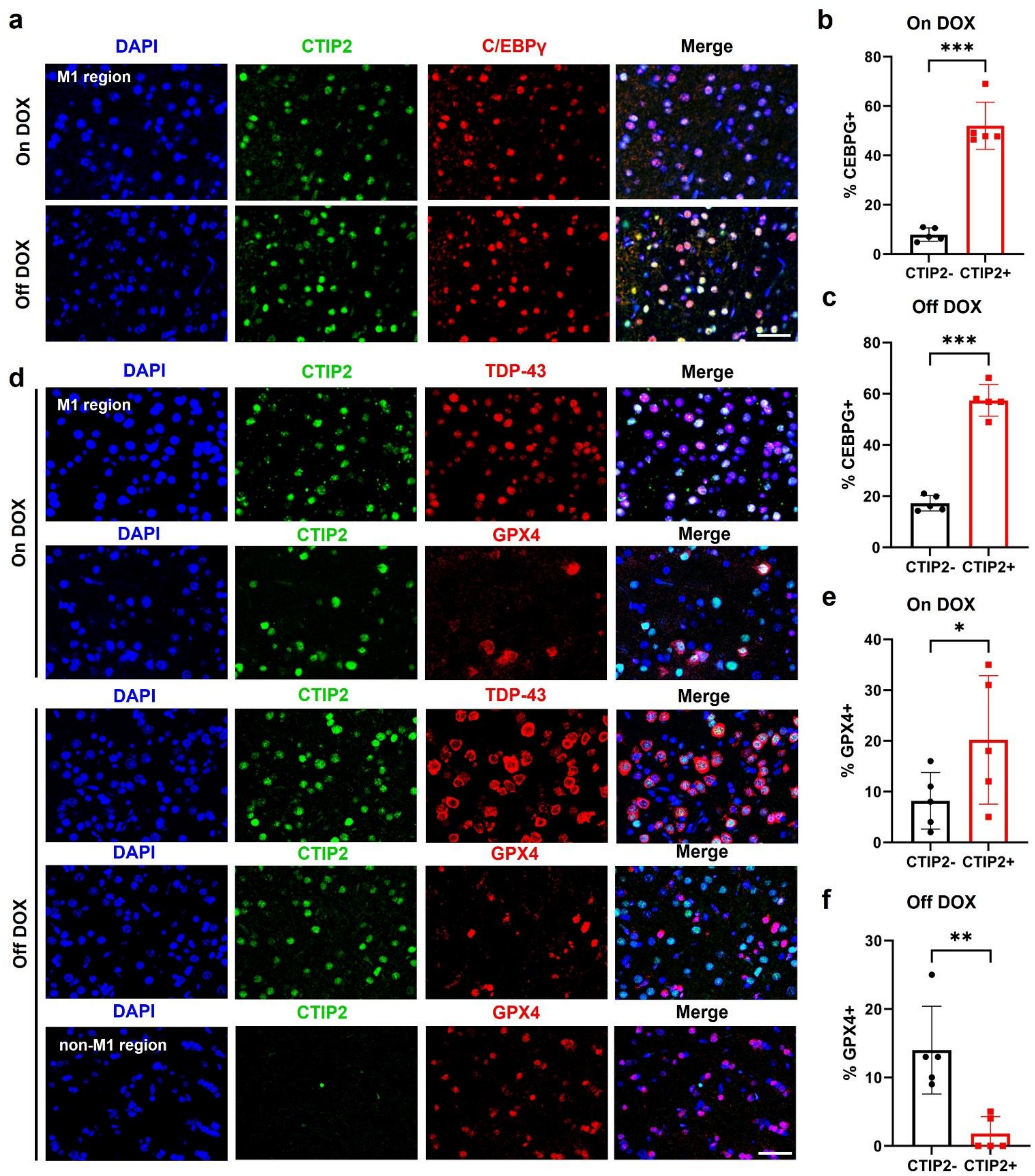
Motor neuron subtype-associated differences in C/EBPγ expression and GPX4 immunoreactivity in rNLS8 mice. **a,** Representative immunostaining images of layer V of the primary motor cortex (M1) in On DOX controls (wild-type, single-transgenic and double-transgenic rNLS8 mice) and double-transgenic rNLS8 mice following four weeks of doxycycline withdrawal (Off DOX). Scale bar, 50 μm. **b,** Quantification of the percentage of C/EBPγ+ cells among CSMNs (CTIP2+) and non-CSMNs (CTIP2-) cells in On DOX controls. ***p < 0.001. **c,** Quantification of the percentage of C/EBPγ+ cells among CSMNs (CTIP2+) and non-CSMNs (CTIP2-) cells in rNLS8 mice after 4 weeks of doxycycline withdrawal (Off DOX). ***p < 0.001. Data in b and c are presented as mean ± SEM (n = 5 mice per group). **d,** Representative immunostaining images showing DAPI, CTIP2 and either TDP-43 or GPX4 in the primary motor cortex of On DOX controls and four-week Off DOX rNLS8 mice. The bottom row shows a non-M1 region in an Off DOX mouse. Scale bar, 50 μm. **e,** Quantification of the percentage of GPX4+ cells among CSMNs (CTIP2+) and non-CSMNs (CTIP2-) cells in On DOX controls. *p < 0.05. **f,** Quantification of the percentage of GPX4+ cells among CSMNs (CTIP2+) and non-CSMNs (CTIP2-) cells in Off DOX rNLS8 mice. **p < 0.01. Data in e and f are presented as mean ± SEM (n = 5 mice per group).

### Disruption of lipid peroxide defence induces TDP-43 mislocalization and nuclear-envelope abnormalities in non-ALS cells

The differential GPX4 immunoreactivity observed in rNLS8 mice prompted us to further investigate whether iron-associated stress directly contributes to TDP-43 pathology at the cellular level. To this end, we treated HEK293T cells with three compounds that perturb pathways associated with iron-dependent lipid peroxidation. These were erastin (5 µM)^35^, which inhibits cystine uptake and depletes intracellular glutathione; RSL3^36^ (50 nM), which directly inhibits GPX4 activity; and sorafenib^37^ (5 µM), a multikinase inhibitor also reported to suppress cystine uptake and promote ferroptosis in certain cellular contexts. Immunostaining for TDP-43 and the stress granule marker G3BP1^38^ allowed us to assess cytoplasmic mislocalization and aggregation of TDP-43 within stress granules. Both erastin and RSL3 treatments led to definite TDP-43 pathology, where TDP-43 colocalized with stress granules, whereas sorafenib did not induce any detectable pathology (**Fig. 3a, b**). To ensure that differences in TDP-43 pathology were not simply due to differential cytotoxicity, we performed a cell viability assay following treatment with each compound for 48 hours. All three ferroptosis inducers significantly reduced cell viability compared to the DMSO control, with no statistically significant difference in viability among the three treatments (**Extended Data Fig. 8a**). The proportion of TDP-43 granules colocalizing with G3BP1-positive granules did not differ significantly between erastin and RSL3 treatments (**Extended Data Fig. 8b**). Despite comparable reductions in cell viability, TDP-43 mislocalization was observed following erastin or RSL3 treatment but not sorafenib treatment (**Fig. 3a, b**). Co-treatment with 0.5 µM Ferrostatin-1 (Fer-1)^39^, a ferroptosis inhibitor, significantly attenuated the TDP-43 pathology induced by both erastin and RSL3.

**Fig. 3.**
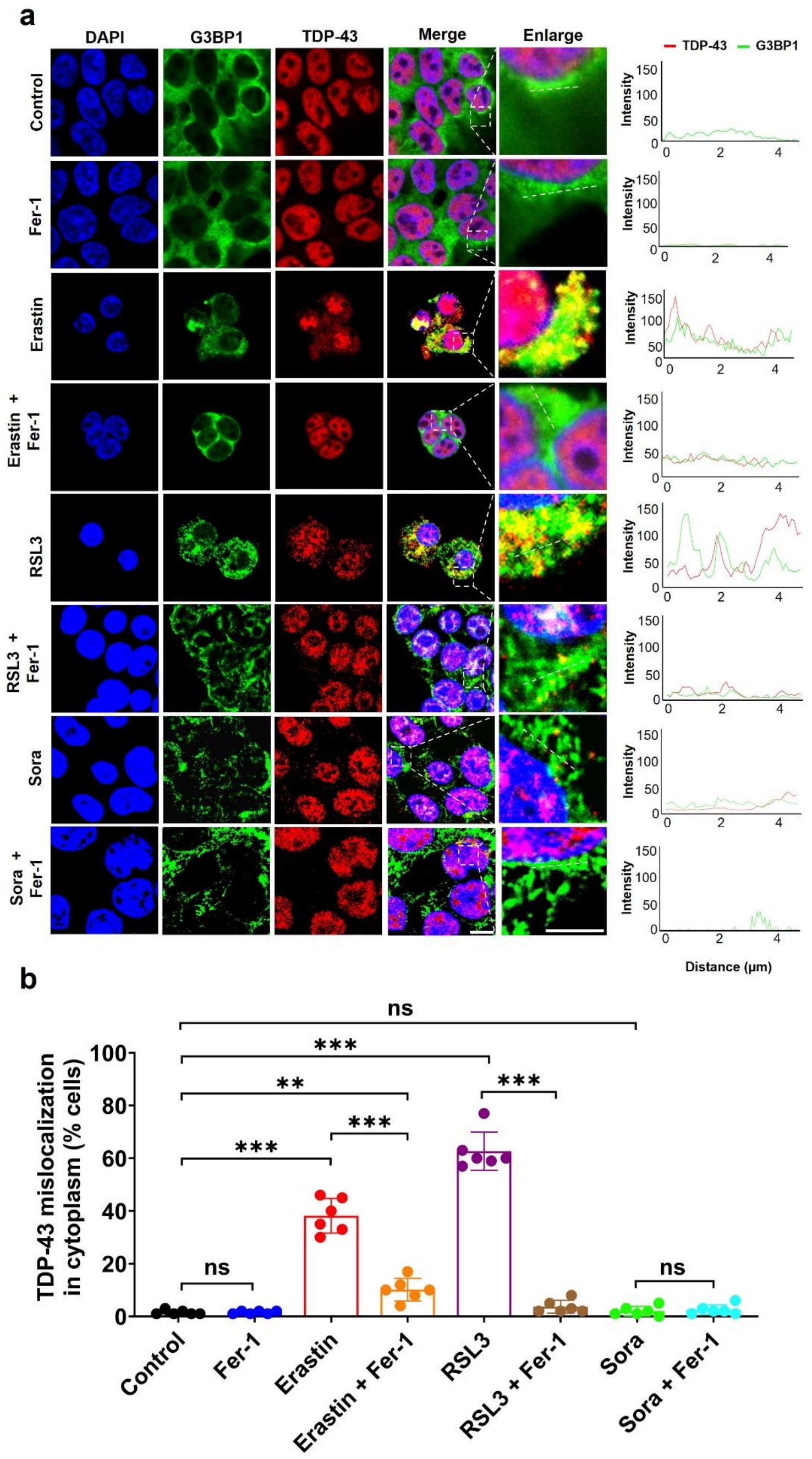
Iron stress induces cytoplasmic localization and aggregation of TDP-43. **a,** Representative immunofluorescence images and intensity plot profiles of HEK293T cells stained for DAPI, G3BP1, and TDP-43. Cells were treated with 5 μM Erastin, 50 nM RSL3 or 5 μM Sora (sorafenib), with or without 0.5 μM Ferrostatin-1 (Fer-1), each for 48 h. Cells treated with DMSO or Fer-1 alone served as controls. The intensity profiles on the right correspond to the dashed lines in the enlarged images. Scale bars, 5 μm. **b,** Quantification of the percentage of cells displaying cytoplasmic TDP-43 mislocalization. Treatment with 0.5 μM Fer-1 attenuates the TDP-43 pathology in cells exposed to Erastin or RSL3. Data are presented as mean ± SEM from biological replicates (n = 6). \*\*\**p* < 0.001, **p < 0.01, ns = not significant.

We subsequently investigated whether stress-induced TDP-43 mislocalization was accompanied by alterations in nuclear-envelope organization. Immunostaining for MAb414, a marker of nuclear pore complexes, revealed discontinuous nuclear rim staining in cells exhibiting cytoplasmic TDP-43 mislocalization (**Fig. 4a, b**). A similar pattern was observed when we stained Lamin B1, a key component of the nuclear lamina (**Extended Data Fig. 9a, b**). These nuclear-envelope abnormalities accompanied stress-induced TDP-43 mislocalization, and both were attenuated by ferrostatin-1 treatment. Together, these results demonstrate that disruption of lipid peroxide defence induces TDP-43 mislocalization and nuclear-envelope abnormalities in non-ALS cells, supporting a direct functional link between iron-associated stress and TDP-43 pathology.

**Fig. 4.**
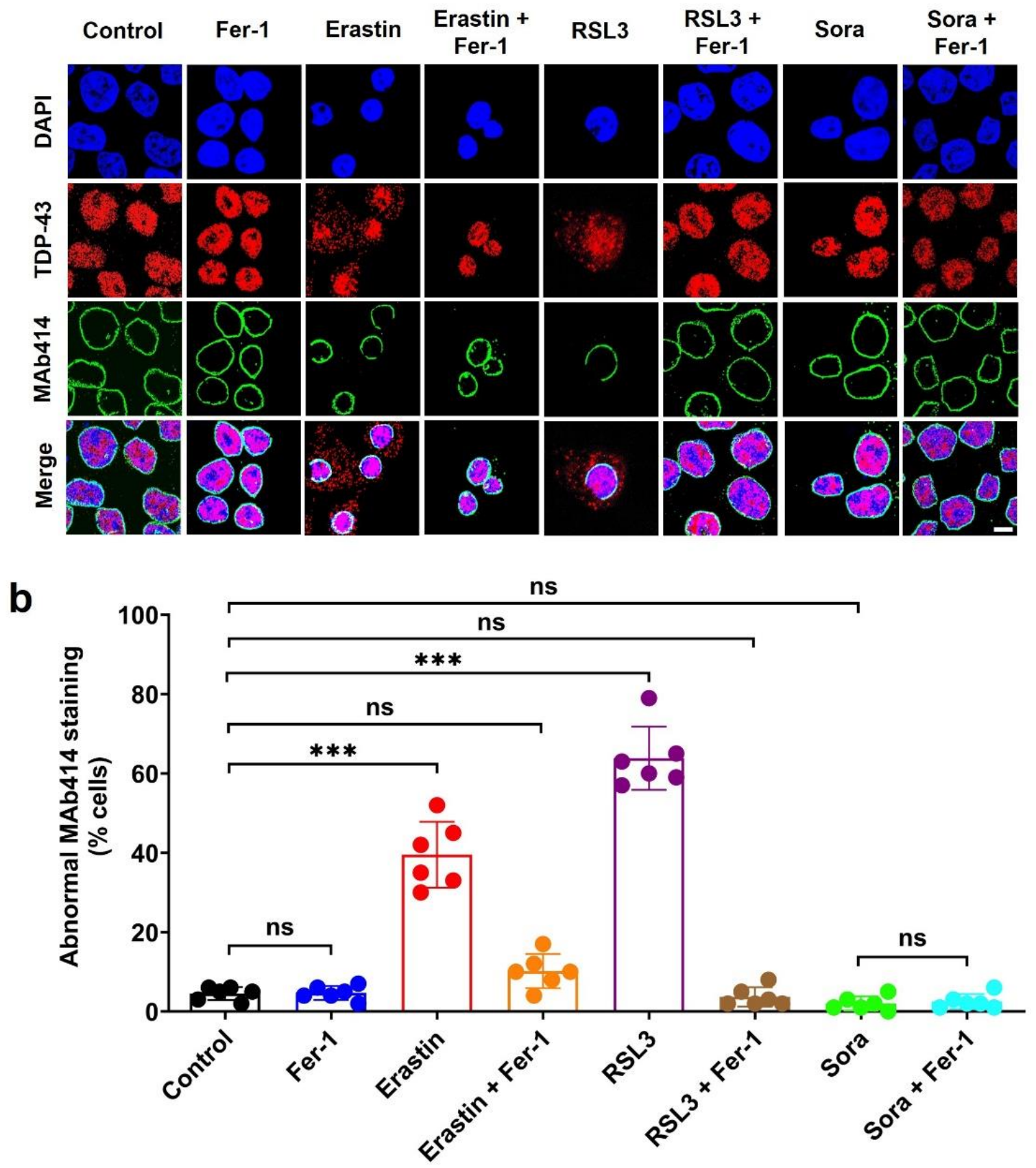
Iron stress induces nuclear pore abnormalities. **a,** Representative immunofluorescence images showing nuclei (DAPI, blue), TDP-43 (red), and nuclear pore complex protein (MAb414, green) in cells under different treatment conditions: Control, Fer-1 (ferrostatin-1), Erastin, Erastin + Fer-1, RSL3, RSL3 + Fer-1, Sora, and Sora + Fer-1. Merged images display colocalization of signals. Ferroptosis inducers (Erastin, RSL3) led to nuclear depletion and cytoplasmic aggregation of TDP-43 and disrupted nuclear pore staining, which were rescued by co-treatment with Fer-1. Scale bar: 5 μm. **b,** Quantification of the percentage of cells showing abnormal MAb414 staining across treatment conditions. Biological replicates n = 6; bars represent mean ± SEM. Statistical significance was determined using appropriate tests (e.g., one-way ANOVA with post hoc comparisons); \*\*\**p* < 0.001, ns = not significant.

### C/EBPγ knockdown attenuates iron-associated stress-induced TDP-43 pathology

Our computational and transcriptomic analyses identified C/EBPγ as a candidate regulator of redox stress-response programs in vulnerable motor neurons, while subsequent pharmacological experiments demonstrated that disruption of lipid peroxide defence promotes TDP-43 mislocalization and nuclear-envelope abnormalities. We therefore investigated whether C/EBPγ contributes to TDP-43 pathology under iron-associated stress. Antisense oligonucleotides (ASOs)^40–42^ were used to suppress C/EBPγ expression in HEK293T cells before exposure to Erastin. Western blot analysis confirmed reduced C/EBPγ protein expression following treatment with C/EBPγ-targeting ASO compared with control ASO (**Extended Data Fig. 10a, b**). Immunofluorescence analysis showed that C/EBPγ knockdown significantly attenuated erastin-induced cytoplasmic TDP-43 mislocalization (**Fig. 5a, b**). Consistently, C/EBPγ knockdown also reduced the proportion of cells exhibiting abnormal MAb414 staining under both erastin- and RSL3-induced stress conditions (**Fig. 5a, c and Extended Data Fig. 11a-c**), suggesting that C/EBPγ contributes to both TDP-43 redistribution and nuclear pore abnormalities under iron-associated stress. However, C/EBPγ knockdown did not restore cell viability under either treatment, and erastin further reduced viability in the presence of C/EBPγ-targeting ASO compared with control ASO, whereas no significant difference between ASO groups was detected following RSL3 exposure (**Extended Data Fig. 12a, b**).

**Fig. 5.**
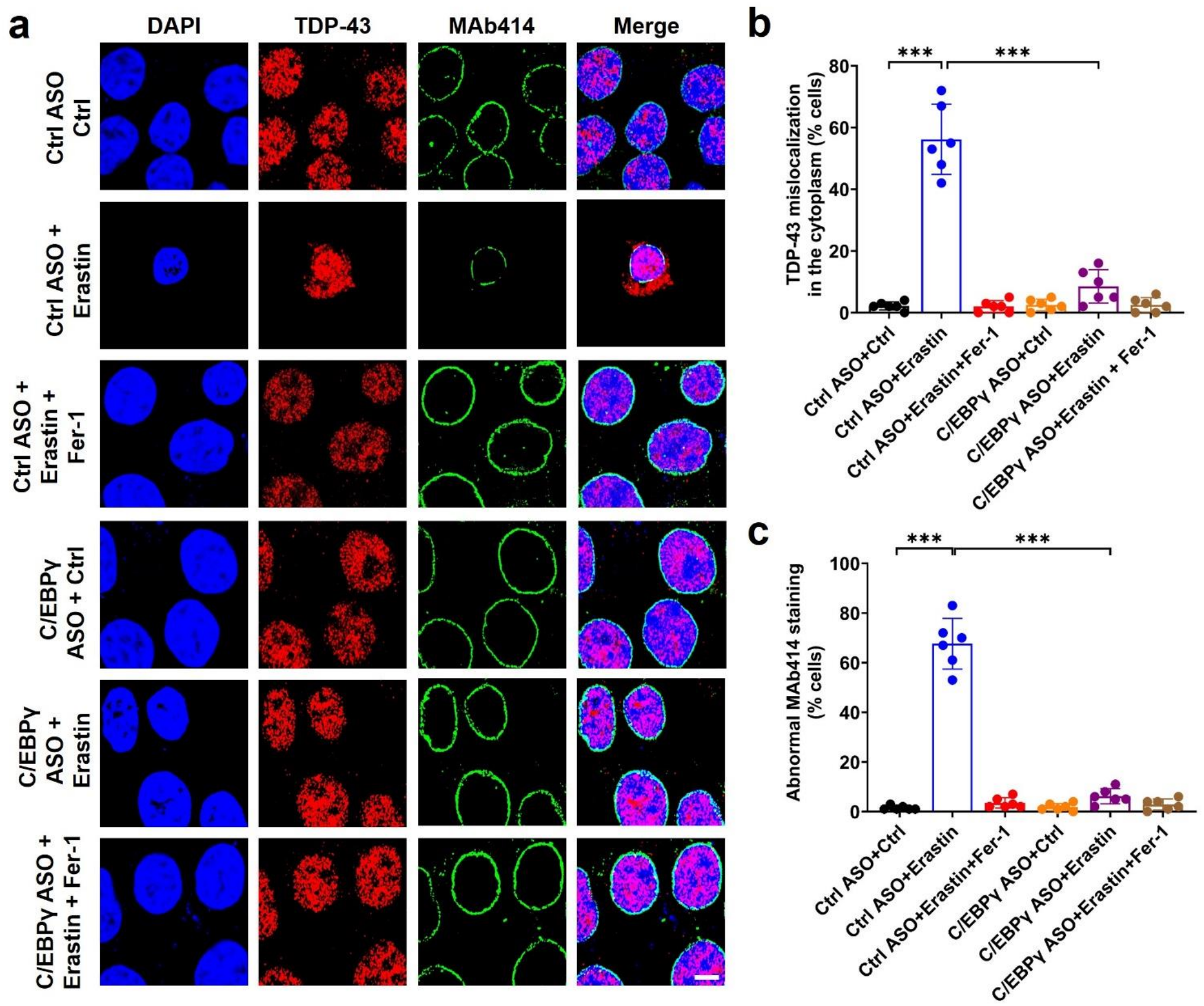
TDP-43 mislocalization and nuclear pore abnormalities under iron stress are reversible by antisense knockdown in HEK293T cells. **a,** Representative immunofluorescence images of HEK293T cells exposed to 5 μM erastin following treatment with control or 20 nM C/EBPγ ASO, with or without Fer-1. Scale bar, 5 μm. **b,** Quantification of the percentage of TDP-43 mislocalization in the cytoplasm across ASO treatment conditions. Biological replicates n=6; bars represent mean ± SEM. \*\*\**p* < 0.001. **c,** Quantification of the percentage of cells showing abnormal MAb414 staining across ASO treatment conditions. Biological replicates n = 6; bars represent mean ± SEM. \*\*\**p* < 0.001.

We next examined whether the C/EBPγ knockdown also attenuated stress-induced TDP-43 mislocalization in human iPSC-derived motor neurons. Erastin treatment induced TDP-43 mislocalization, whereas C/EBPγ-targeting ASOs significantly attenuated this effect, helping to restore normal TDP-43 localization (**Fig. 6a, b**). In human iPSC-derived motor neurons, Western blot analysis further showed that C/EBPγ-targeting ASO reduced C/EBPγ and phosphorylated TDP-43 (p-TDP-43) levels while increasing GPX4 expression (**Extended Data Fig. 13a-d**). In complementary experiments, erastin increased p-TDP-43 levels in human iPSC-derived motor neurons, whereas levels with ferrostatin-1 co-treatment did not differ significantly from DMSO controls (**Extended Data Fig. 13e, f**). By extending these observations from HEK293T cells, we demonstrate a role for C/EBPγ in modulating stress-associated TDP-43 pathology in human motor neurons.

**Fig. 6.**
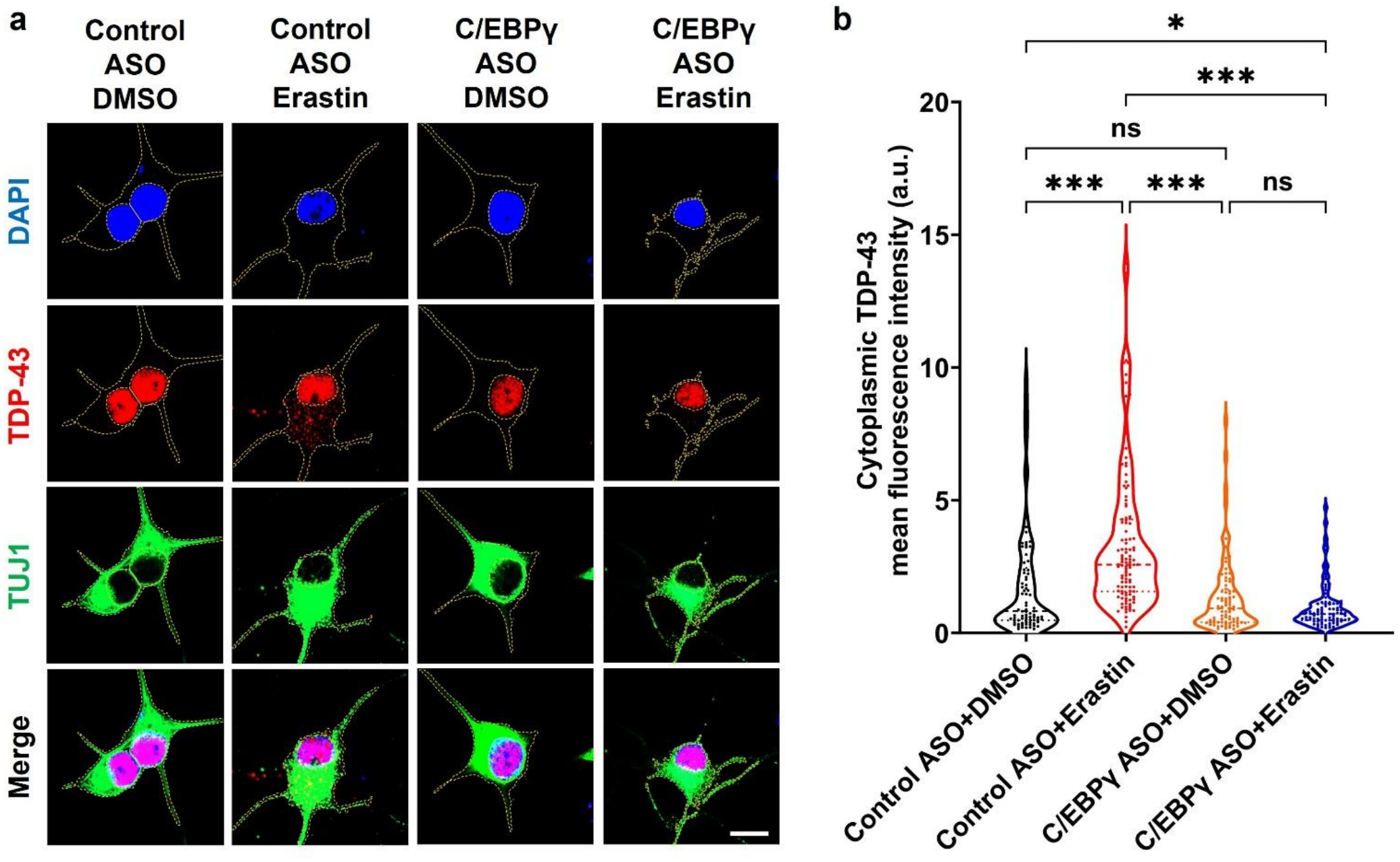
C/EBPγ ASO reduces Erastin-induced extranuclear TDP-43 mislocalization in human iPSC-derived motor neurons. **a,** Representative images of human iPSC-derived motor neurons treated with a C/EBPγ-targeting ASO or a non-targeting control ASO from day 21 to day 28, followed by 12 h exposure to 1 μM Erastin or DMSO control on day 28. TDP-43 is shown in red, TUJ1 in green and DAPI in blue. Yellow dashed lines outline nuclei, cell bodies and discernible neurites based on the corresponding DAPI and TUJ1 signals. Columns show control ASO + DMSO, control ASO + erastin, C/EBPγ ASO + DMSO and C/EBPγ ASO + erastin, from left to right. Scale bar, 10 μm. **b,** Quantification of cytoplasmic TDP-43 mean fluorescence intensity, expressed in arbitrary units (a.u.). Violin plots show the distributions of individual ROI measurements. Data were pooled from four independent motor neuron differentiations. The numbers of image ROIs were 82, 111, 84 and 91 for the four groups, respectively, in the order shown. Statistical significance was assessed using ordinary one-way ANOVA followed by Tukey’s multiple-comparisons test. ns, not significant; *P < 0.05; ***P < 0.001.

## Discussion

Our pretrained single-cell foundation model linked specific redox programmes to CSMN identity in the human motor cortex. Withholding genes involved in the oxidative stress response or sulfur amino acid metabolism reduced the CSMN identity score more in CSMN nuclei than in donor-matched non-CSMN nuclei. This difference was evident even in control donors, raising the possibility that redox programmes associated with cell identity contribute to selective vulnerability in ALS. C/EBPγ targets were enriched in programmes governing the oxidative stress response and detoxification of reactive oxygen species, prompting us to test whether C/EBPγ influences the response of human motor neurons to iron-associated stress. In wild-type human iPSC-derived motor neurons, a C/EBPγ-targeting ASO attenuated the erastin-induced increase in cytoplasmic TDP-43. These findings support the use of this cellular model to test how regulators implicated by human motor cortex data influence endogenous TDP-43 localization under stress.

The increase in cytoplasmic TDP-43 after erastin exposure does not by itself establish that the motor neurons underwent ferroptosis. Ferroptosis is driven by iron-dependent phospholipid peroxidation^13^, a process that GPX4 limits by reducing phospholipid hydroperoxides^43^. In our cellular models, disrupting cystine uptake with erastin or GPX4 activity with RSL3 promoted TDP-43 mislocalization, which was attenuated by ferrostatin-1. Prior work has also linked glutathione depletion to pathological changes in TDP-43^23,44^. These findings are consistent with a contribution from lipid oxidative stress, although they do not establish lipid peroxidation as the direct cause of TDP-43 redistribution or demonstrate ferroptotic cell death. The accompanying abnormalities in nuclear pore and lamina staining suggest a possible relationship between oxidative stress, nuclear-envelope organization and TDP-43 localization. Whether these changes contribute to TDP-43 mislocalization or occur as a consequence of cellular stress remains unresolved. The effects of C/EBPγ knockdown further suggest that transcriptional stress-response programmes may influence how cells respond to these perturbations. Together, these observations suggest that iron-associated and lipid oxidative stress contribute to TDP-43 pathology without necessarily triggering ferroptotic cell death.

Emerging therapeutic strategies targeting iron metabolism and lipid peroxidation aim to mitigate iron-dependent lipid peroxidation and associated cellular damage in neurodegenerative diseases such as ALS and FTD. Iron chelators such as deferoxamine (DFO), deferiprone (DFP), and deferasirox (DFX) can reduce redox-active iron, although their effects on ALS-related TDP-43 pathology remain uncertain^45^. Dexrazoxane (DXZ)^46^ has iron-chelating activity and is used clinically to reduce doxorubicin-associated cardiotoxicity. The hepcidin-targeting agents LY2787106 and NOX-H94^47^ have been studied in conditions involving altered iron availability, but their effects on ALS-related TDP-43 pathology remain unknown. Beyond iron metabolism, antioxidant and lipid-metabolic pathways provide complementary targets for investigation. Supplementation of selenium (Se)^48^, which supports selenoprotein function, has enhanced GPX4-associated protective responses in experimental models of stroke. Sitagliptin, a type 2 diabetes drug, has been associated with NRF2 activation in non-neuronal models. Zileuton^49^, a 5-lipoxygenase inhibitor, has shown protection against glutamate-induced oxidative damage in experimental systems. Our findings extend these therapeutic perspectives by identifying a functional link between iron-associated stress and TDP-43 pathology and demonstrating that C/EBPγ suppression attenuates stress-induced TDP-43 mislocalization.

Our study addresses the selective vulnerability of CSMNs in ALS and identifies subtype-associated differences in redox stress responses that may contribute to their susceptibility to TDP-43 pathology. Several limitations in the work presented here define the next steps. Computational analysis predicts the importance of gene programmes for neuronal identity but does not establish their functional dependence, and GPX4 immunostaining does not directly quantify iron availability or lipid peroxidation. The HEK293T assays provide a tractable model of stress-associated TDP-43 redistribution, while the human iPSC-derived motor neuron experiments offer a more disease-relevant cellular context without ALS-associated mutations. Future work should directly measure lipid peroxidation in defined motor neuron subtypes, determine whether C/EBPγ regulates these pathways, and establish whether its modulation alleviates TDP-43 pathology and preserves neuronal survival in ALS models. Despite the early nature of this work, our findings highlight subtype-specific redox stress responses as a potential contributor to selective CSMN vulnerability in ALS and identify C/EBPγ as a candidate therapeutic target for mitigating TDP-43 pathology.

## Acknowledgements

We thank Jackson Zheng from Gustavus Adolphus College for informative suggestions on the design of ASOs in this work.

## Author contributions

R.J., Q.W., Q.L., and F.T. conceived the study, developed the central hypothesis, and designed the experiments. R.J., D.J., Q.L., and K.R. performed bioinformatic, computational, and quantitative analyses of human patient and animal model datasets. R.J., D.J., J.Z., and. K.R., designed and conducted iron-associated stress experiments in HEK293T cells and performed the associated quantitative analyses. J.Z. designed the ASOs. R.J., Q.W., L.J., and S.T. performed immunohistochemical experiments and quantitative analyses using the rNLS8 models. Q.W. designed and conducted experiments using human iPSC-derived motor neurons and performed the corresponding data analyses. T.H. and L.C. performed Western blot experiments to validate C/EBPγ knockdown efficiency. L.C., S.T., Y.Z., and W.W. contributed to the preparation, characterization, and experimental analysis of animal and cellular models. Q.W. and D.J. developed and optimized the image-processing and quantification workflows for TDP-43 mislocalization pathology and CTIP2-positive motor neuron-associated pathology, with input from R.J., Q.L., S.B.R., and F.T. S.B.R. contributed resources, scientific guidance, and supervision. F.T. supervised the study, coordinated the project, and acquired funding. R.J., Q.W., Q.L., J.Z., and F.T. drafted the manuscript. All authors contributed to the interpretation of the results, revised the manuscript critically, and approved the final version.

## Materials and Methods

### Single-nucleus RNA-seq dataset and cell classes

Single-nucleus RNA-seq counts of primary motor cortex (BA4) were obtained from Pineda *et al.* ^50^. CSMN were VAT1L_EYA4 and VAT1L_THSD4 excitatory neurons, non-CSMN were PCP4_NXPH2 layer V extratelencephalic neurons, and all 44 donors with at least one CSMN nucleus were included (13 PN, 15 sALS, 16 C9-ALS). All 1,061 CSMN were retained, and min (n CSMN, n non-CSMN) non-CSMN nuclei were sampled at random within each donor (1,017 nuclei). One sALS donor contributed CSMN nuclei only, so analyses that compare the two cell classes within the same donor used 43 donors (13 PN and 30 ALS). Analysis used the 19,341 genes shared with the UCE vocabulary, with symbols completed from the GEO 10x feature files.

### Program library and random gene sets

GO Biological Process, Reactome and Hallmark gene sets (MSigDB) were restricted to genes in the UCE vocabulary detected in at least 5% of CSMN or of non-CSMN nuclei and to sizes of 15 to 300 genes. GO and Reactome sets were clustered by complete linkage on Jaccard distance, cut at Jaccard ≥ 0.5 within clusters, and the medoid of each cluster was kept; Hallmark sets were kept as is, giving 2,807 programs (2,117 GO BP, 640 Reactome, 50 Hallmark). The null comprised 300 random gene sets, 30 log-spaced sizes from 15 to 300 genes with 10 replicates each, matched to the expression distribution of library genes.

### In silico program deletion and the CSMN identity axis

The pretrained 4-layer UCE model^24^ was used with its parameters held fixed. UCE represents a cell as a sentence of gene tokens sampled from its transcriptome. For each nucleus, 1,024 genes were sampled with replacement probability proportional to log1p(count), as in UCE, using a fixed seed per nucleus that was reused for every embedding reported here. For a deletion, only the draws falling on genes of the deleted program were re-drawn from the renormalised distribution over the remaining genes, so the baseline and deleted sentences shared all other tokens and the chromosome order.

Baseline embeddings were L2-normalised and an L2-regularised logistic regression (C = 1,000) was fitted to separate CSMN from non-CSMN, with 5-fold cross-fitting by donor balanced for PN, sALS and C9-ALS. Each nucleus was scored by the model that had not seen its donor, and the identity shift of a deletion is the change in this log-odds, reported as −Δ log-odds so that positive values indicate loss of CSMN identity. Shifts were averaged within donor and cell class and then across donors.

### Coverage-matched statistics, marker filter and redox program selection

For each group (PN or ALS; CSMN or non-CSMN), the deletion shift of random gene sets was regressed on log coverage, the fraction of input tokens a program occupies, and the log absolute residual was regressed on log coverage to model the spread; each program’s residual divided by its predicted spread gave a z score, rescaled so that random sets had SD 1. Dependence was scored from the effect in CSMN, and specificity from the difference between the CSMN and non-CSMN effects, with two-sided normal P values corrected by Benjamini-Hochberg (BH). To keep identity markers from driving the ranking, CSMN-versus-non-CSMN differentially expressed genes were identified by pseudobulk DESeq2 (FDR < 0.05, |log2 fold change| ≥ 1), programs in which they carried 10% or more of CSMN input tokens were excluded, and the null was restricted to the 117 random sets passing the same filter, leaving 1,282 programs for ranking. Functional categories were assigned manually for display only.

Programs covering redox state and lipid peroxidation were selected from these 1,282 by matching program names against 14 keywords (Supplementary Table 2), giving 14 programs, of which nine were kept in order of CSMN dependence whenever a program’s gene content was distinct from every program already kept (Jaccard < 0.3 and under 60% of the smaller set’s genes shared). Each of the nine was also compared with the 30 marker-filtered random sets closest to it in CSMN coverage, and CSMN-specific z was recomputed separately for each CSMN subtype (VAT1L_EYA4, 43 donors; VAT1L_THSD4, 40 donors) against all non-CSMN of the same donor, and separately within PN (13 donors) and ALS (30 donors), with BH across the nine.

### Transcription factor target enrichment

CollecTRI^29^ transcription factor to target links were used, with complexes (AP-1 and NF-κB) split into member factors, self-edges excluded, edges kept when both factor and target were detected in at least 5% of nuclei, duplicates collapsed by mean sign and zero-sign edges removed.

For each factor with at least 15 targets in the 19,341-gene universe, counted before the detection filter, programs enriched for its targets were identified by hypergeometric test (BH FDR < 0.05 within the factor). For the 256 factors with at least five such programs, a running enrichment score weighted by |z| was computed along the 1,282 programs ranked by CSMN dependence z or by CSMN specificity z, with NES and P from 1,000 permutations of the program labels and BH across factors. Families were assigned from GO annotation of the factor gene, stress response from integrated stress response signaling or the response to oxidative, ER or chemical stress, and lipid and sterol from regulation of lipid or sterol metabolic process. Enrichment of each factor’s targets in each of the nine programs and in the union of those that reached significance in ALS CSMN (285 genes) was tested by hypergeometric test with BH across 468 factors.

The regulon of the factor taken forward was tested for GO Biological Process enrichment by one-sided hypergeometric test against all genes detected in at least 5% of nuclei, using MSigDB C5 GO:BP sets of 15 to 1,000 background genes (3,439 terms) with BH across terms. The five most enriched terms were retained as functional modules, response to oxidative stress (GO:0006979), regulation of lipid metabolic process (GO:0019216), regulation of apoptotic signaling pathway (GO:2001233), ERK1 and ERK2 cascade (GO:0070371) and regulation of autophagy (GO:0010506), and each target was assigned to one module.

### Donor-level expression analysis

Counts were normalized to 10,000 per nucleus, log1p-transformed and averaged per donor and cell class for donors with at least five nuclei of that class (88 profiles; PN CSMN, 12 donors; PN non-CSMN, 14; ALS CSMN, 30; ALS non-CSMN, 32). This analysis used all 2,115 PCP4_NXPH2 nuclei from 48 donors, so three donors outside the 44-donor screen cohort contributed non-CSMN profiles. Cell-type differences were tested within donors having both cell types (PN, n = 12; ALS, n = 30) by two-sided paired t test with Cohen’s dz. Disease effects within each cell type, and the disease by cell-type interaction, were tested by two-sided Welch t test with Hedges’ g.

For the factor identified by the screen (C/EBPγ, CEBPG transcript) with ATF3, ATF4 and DDIT3, BH was applied across 20 tests (four genes by five contrasts), and significant results were repeated with the paired Wilcoxon signed-rank test. For its CollecTRI targets, values were z-scored across the 88 profiles and averaged with equal weight within each group, and BH was applied across 184 cell-type tests (92 genes, the 91 targets plus CEBPG, by two donor groups) and 276 disease tests (92 genes by three contrasts). Agreement between PN and ALS was assessed by the sign of dz and by the Pearson correlation of dz across the 31 targets in these modules.

The comparison of α and γ motor neurons used adult mouse spinal cord data from intact animals (GSE161621^10^), and for control versus C9-ALS corticospinal motor neurons, adult human motor cortex data from GSE219280^30^ (Li *et al*., 2023; 43,686 nuclei, 17 donors comprising 6 control, 6 C9-ALS and 5 C9-FTD; motor cortex samples of control and C9-ALS donors were used). Significance was assessed by Wilcoxon rank-sum test.

### Mouse models of ALS

The inducible rNLS8 mouse model of TDP-43 proteinopathy was generated as previously described (Walker *et al.*, 2015^51^; Spiller *et al.*, 2018^33^). Briefly, transgenic mice expressing the tetracycline-controlled transactivator under the human neurofilament heavy chain promoter (NEFH-tTA; B6;C3-Tg(NEFH-tTA)8Vle/J, The Jackson Laboratory, stock no. 025397) were crossed with mice carrying a tetracycline-responsive human TARDBP transgene with a mutated nuclear localization signal (tetO-hTDP-43ΔNLS; B6; C3-Tg(tetO-TARDBP*)4Vle/J, The Jackson Laboratory, stock no. 014650). The resulting double-transgenic offspring, referred to as rNLS8 mice, express human TDP-43ΔNLS in a doxycycline (Dox)-dependent manner, predominantly in neurons of the brain and spinal cord.

To suppress transgene expression, mice were maintained on Dox-containing chow (200 mg/kg; Bio-Serv). At 10 weeks of age, Dox-containing chow was replaced with a matched control diet without Dox to induce human TDP-43ΔNLS expression. Under these conditions, the mutant human TDP-43 protein accumulates in the neuronal cytoplasm, recapitulating key pathological features of ALS-associated TDP-43 proteinopathy. Mice were genotyped using genomic DNA obtained from tail biopsies following the strain-specific PCR protocols provided by The Jackson Laboratory. For the histological analyses shown in Fig. 2, wild-type, single-transgenic and double-transgenic rNLS8 mice maintained on doxycycline were pooled as On DOX controls. The experimental group comprised double-transgenic rNLS8 mice following four weeks of doxycycline withdrawal. All animal experiments were conducted in accordance with institutional animal care guidelines and protocols approved by the Institutional Animal Care and Use Committee (IACUC) of Beth Israel Deaconess Medical Center.

### HEK293T cell culture and immunofluorescence staining

HEK293T cells are incubated in a 37℃ 5% CO_2_ incubator, with a ratio of 1:5 and 1:6 each time for splitting. All the experiments are carried out before being passaged for more than 10 times. The cell medium used for culture is Dulbecco’s Modified Eagle Medium (DMEM, Corning, 10-013-CV), with addition of Fetal Bovine Serum (FBS, Thermo Fisher Scientific, A5256701) of 10% the total volume and Penicillin-Streptomycin of 1% the total volume from 100x stock (Thermo Fisher Scientific, 10378016). Each 150mm dish has a final volume of 20ml cell medium and each well in 24-well plate has 1ml. We use TrypLE (Gibco, 12605028) to digest cells for passaging, and the time for digestion is controlled within one minute before adding the same volume of cell medium to terminate the digestion and remove cells from the bottom of the plates. 12mm slides for confocal are precoated with 0.05% Poly-D-Lysine (PDL, Thermo Fisher Scientific, A3890401) in 24-well dishes overnight in the 37 ℃ 5% CO_2_ incubator, then rinse with ddH_2_O and dry up for inoculation of cells. Use Trypan blue to examine the concentration of cell lysate and ensure each well has 25,000 cells for inoculation. Following drug treatment, cells were fixed with 4% paraformaldehyde (PFA) for 10 min at 4 °C and washed three times with phosphate-buffered saline (PBS, Boston BioProducts, BM-220X, diluted to 1×). Cells were then blocked with a solution containing 5% horse serum and 1% Triton X-100 (Sigma-Aldrich, X100) for 2 h at room temperature. Primary antibodies were diluted 1:500 in blocking solution and incubated overnight at 4 °C. After three washes with PBS, cells were incubated with secondary antibodies diluted 1:600 in PBS for 2 h at room temperature. Following three additional PBS washes, coverslips were mounted onto glass slides using 6.5 µL of DAPI Fluoromount-G® (SouthernBiotech, Cat. No. 0100-20) and sealed with nail polish. Unless otherwise specified, 400 µL of solution was used per well for fixation, blocking, antibody incubation, and washing steps.

### Human iPSC-derived motor neuron experiments

Human iPSCs were differentiated into motor neurons using an NGN2-based protocol combined with retinoic acid (RA) and Smoothened agonist (SAG), as previously described. Briefly, NGN2 expression was induced to promote neuronal differentiation, while RA and SAG were applied to direct motor neuron specification. Differentiated motor neurons were maintained in neuronal culture medium for subsequent experiments. From day 21 to day 28 of differentiation, cells were treated with either control antisense oligonucleotides (ASOs) or C/EBPγ-targeting ASOs. On day 28, motor neurons were exposed to 1 μM erastin for 12 h to induce cellular stress. Cells were subsequently collected for immunofluorescence staining or Western blot analysis to assess TDP-43 localization and associated protein expression.

### Western blot analysis

Cells were washed with ice-cold PBS and lysed in EBC lysis buffer (0.5% NP-40, 120 mM NaCl, and 50 mM Tris-HCl, pH 7.5) supplemented with protease and phosphatase inhibitors. Cell lysates were centrifuged at 12,000 × g for 10 min at 4°C, and the supernatants were collected for protein quantification using a Bio-Rad protein assay. Equal amounts of protein were separated by 8-15% SDS-PAGE and transferred onto polyvinylidene difluoride (PVDF) membranes. Membranes were blocked with 5% nonfat milk in TBST for 1 h at room temperature and incubated with primary antibodies against C/EBPγ, GPX4, phosphorylated TDP-43, total TDP-43, and Vinculin overnight at 4°C. After three washes with TBST, membranes were incubated with appropriate secondary antibodies for 1.5 h at room temperature, followed by three additional washes. Protein bands were visualized and quantified using ImageJ. The relative expression levels of C/EBPγ, GPX4, and phosphorylated TDP-43 were normalized to Vinculin.

### Experiments of the rNLS8 mouse

Immunostaining and quantification were performed to assess C/EBPγ and GPX4 positivity in CTIP2-positive and CTIP2-negative neurons in On DOX controls and four-week Off DOX rNLS8 mice. The layer V M1 motor region, critical for motor function, was selected as the primary site of analysis, with a focus on C/EBPγ expression in CTIP2-positive (CTIP2+) and CTIP2-negative (CTIP2-) cell populations. rNLS8 mice, expressing a mutated form of the human TDP-43 protein, provided a model for studying protein mislocalization and aggregation relevant to neurodegenerative diseases such as ALS and FTD. Immunostaining was utilized to visualize the localization and distribution of C/EBPγ, TDP43, and GPX4, while quantification allowed for precise measurement of expression levels across cellular groups. Within each DOX condition, the percentages of C/EBPγ-positive and GPX4-positive neurons were compared between CTIP2-positive and CTIP2-negative populations. Analyses were extended beyond the M1 motor region to capture potential effects in other areas.

### ASO designs

ASOs were designed as follows. Target mRNA acquisition is retrieved full-length mRNA sequences for ATF3 and C/EBPγ from NCBI Nucleotide-GenBank. ASO initial design is from Sfold-Soligo: input full-length mRNA sequences into Sfold-Soligo to generate ASO candidates, selected 20-nt ASOs with moderate GC content (40%-60%) and excluded sequences containing polyG and retained those with binding energies < -8 kcal/mol. BLAST was chosen for off-target screening, manually screening ASO candidates against off-target RNAs via BLAST, ensuring a minimum of four mismatches. Then schedule the secondary structure analysis (mfold): predicted mRNA structure to identify ASO target regions within accessible structures such as loops and hairpins, and candidates with pronounced self-folding were excluded. After that, use DINAMelt for homodimerization prediction, making sure that eliminated ASOs are with strong homodimerization propensities. Finally, for chemical modifications: fully PS-modified ASO for *in vitro* and 2’-MOE gapmer with 5-mC at CG sites for enhanced stability for *in vivo*. For the Control ASO, the design result was a scrambled, PS-modified control ASO (5’-CTTTTGGACACTCGGGTGAT-3’), with no significant interactions with target or off-target mRNAs (validated via BLAST). For ASO quantification: the qRT-PCR with SYBR Green was chosen to bind double stranded DNAs. ATF3 primers for human are front 5′-CGAAGACTGGAGCAAAATG-3′ and reverse 5′-AGGTTAGCAAAATCCTCAAATAC-3′, ATF3 primers for mouse are front 5′-CGAAGACTGGAGCAAAATG-3′ and reverse 5′-AGGTTAGCAAAATCCTCAAATAC-3′. CEBPG primers for human are front 5′-GAAAAAGAGCCGGTTGAAAAGC-3’ and reverse 5′-ACTGTACGTTGTCTGCAAGGT-3’.

### Statistical analysis

Experimental data were analysed in GraphPad Prism 10. Analyses of the single-nucleus transcriptomic data were performed in Python 3.13.5 with NumPy, SciPy, statsmodels, scikit-learn and pandas, and are described in the preceding sections. Each experiment was repeated independently at least three times, and the number of biological replicates is stated in each figure legend. Bar graphs show the mean with the standard error of the mean, with individual replicates plotted. Two groups were compared by two-tailed Student’s t test, paired where both measurements came from the same animal or the same culture and unpaired otherwise. Designs with one factor and more than two groups were compared by one-way ANOVA and designs with two factors by two-way ANOVA, each followed by correction for multiple comparisons. Significance was set at P < 0.05, with *P < 0.05, **P < 0.01 and ***P < 0.001, and ns denoting P ≥ 0.05.

### Data availability

The authors declare that the majority of data supporting the findings of this study are available within the article and the supplementary materials. Additional data that support the findings of our study are available from the corresponding authors upon request.

## Extended Data Figures

**Extended Data Fig. 1.**
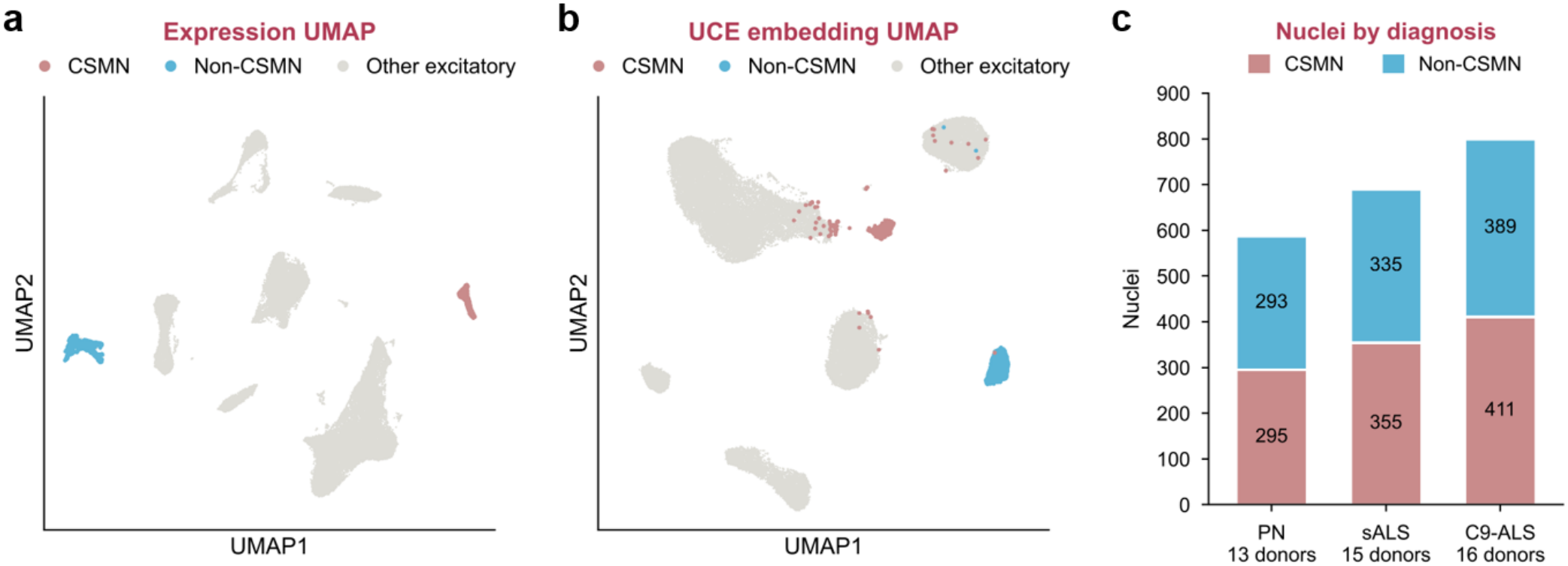
CSMN and non-CSMN separate cleanly in expression space and in the frozen UCE embedding. **a**, UMAP of gene expression of all excitatory nuclei. Pink, the 1,061 CSMN analysed; blue, the 1,017 donor-matched non-CSMN analysed; grey, other excitatory nuclei. **b**, UMAP of the frozen UCE embedding, same colouring. **c**, Analysed nuclei per diagnosis (PN, 295 CSMN and 293 non-CSMN from 13 donors; sALS, 355 CSMN from 15 donors and 335 non-CSMN from 14 of these donors; C9-ALS, 411 and 389 from 16 donors).

**Extended Data Fig. 2.**
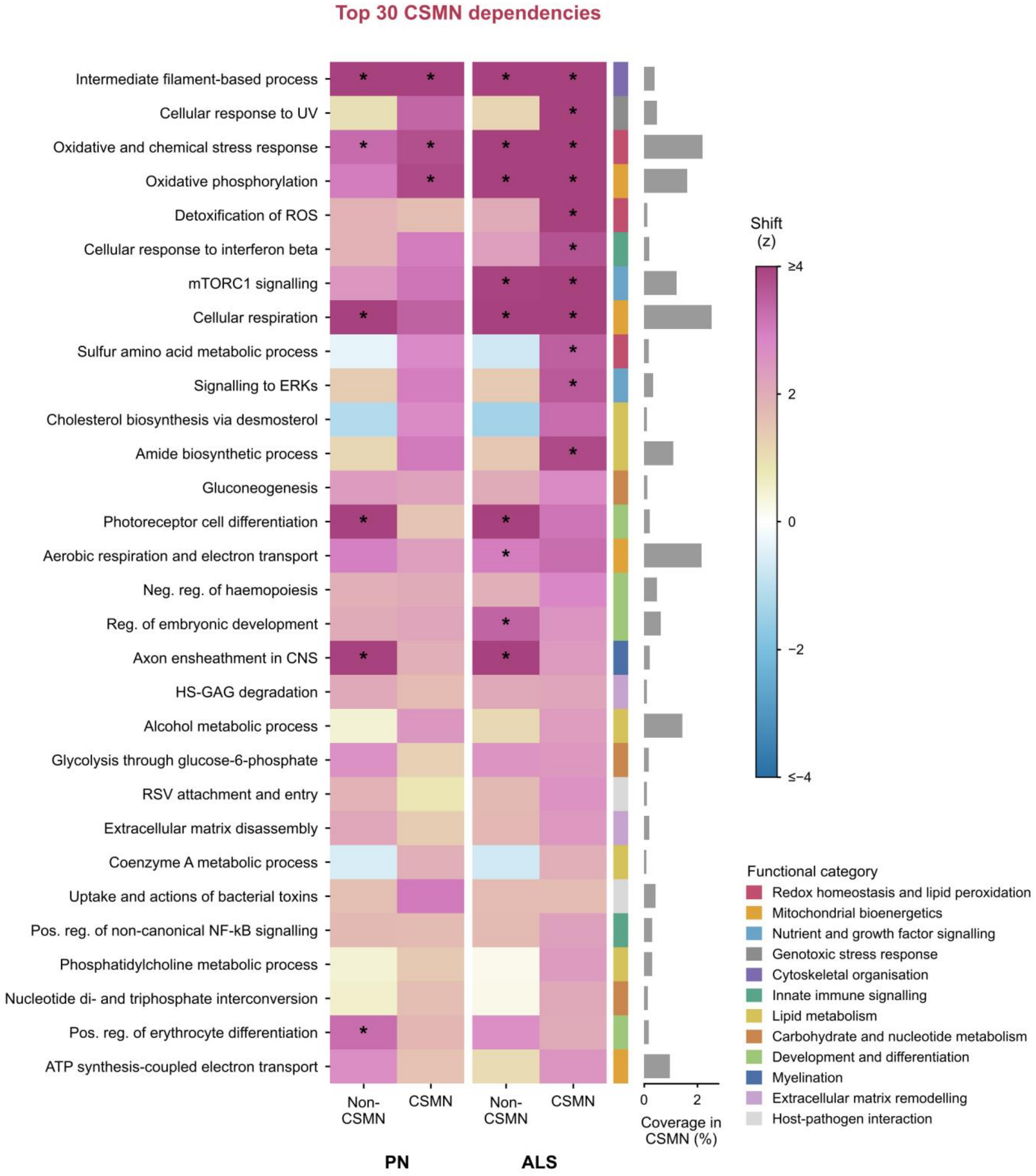
Top 30 CSMN dependencies from the unbiased deletion screen. Extension of Fig. 1b to the 30 highest-ranked marker-filtered programs. Colour, deletion shift z per group relative to coverage-matched random gene sets; * BH FDR < 0.05; side strip, functional category; grey bars, share of CSMN tokens covered by the program. Categories are assigned manually for display only.

**Extended Data Fig. 3.**
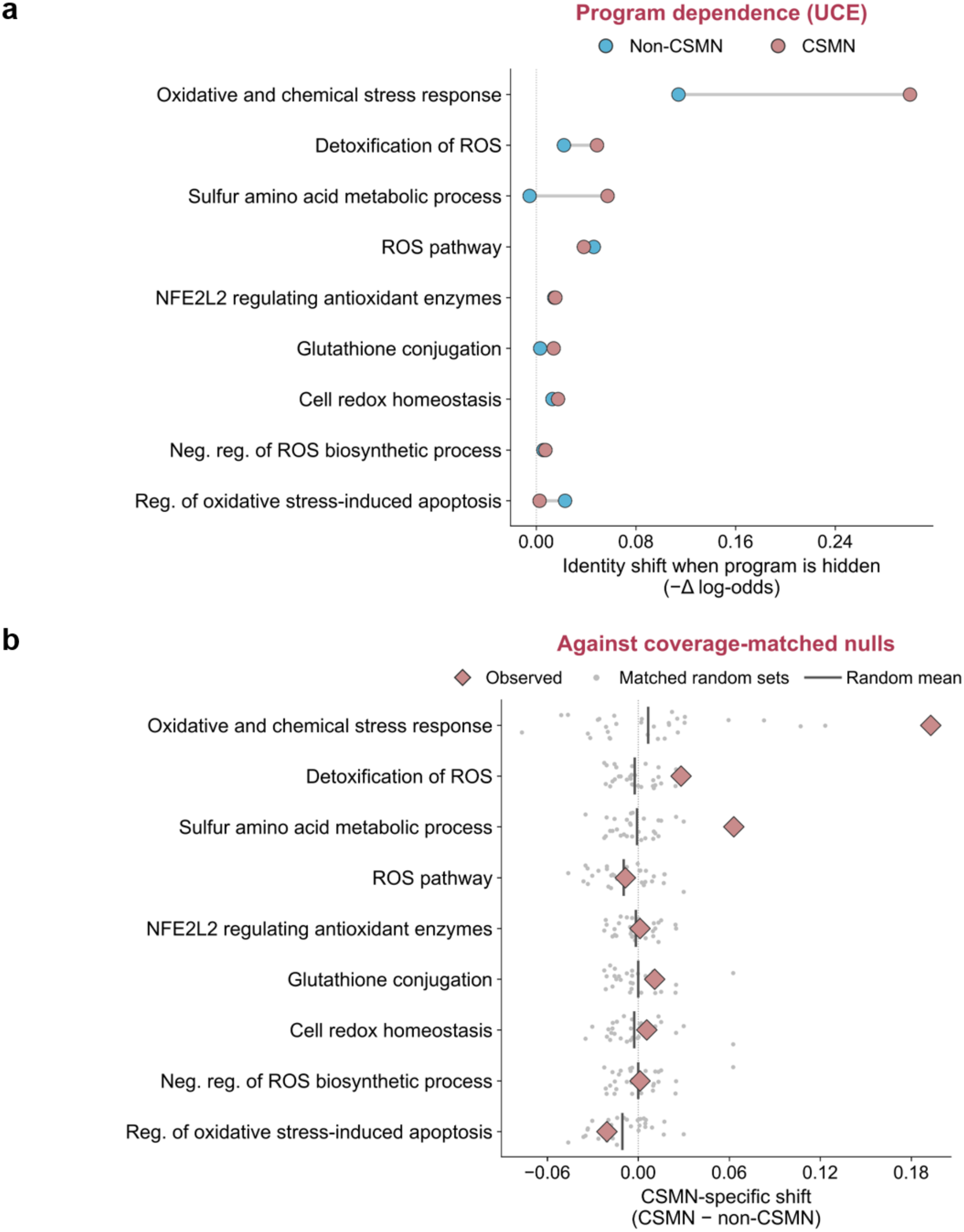
Hiding redox and lipid peroxidation programs from UCE shifts CSMN more than non-CSMN, beyond coverage-matched random gene sets. **a**, Identity shift when each of the nine programs of Fig. 1c is hidden from UCE (−Δ log-odds on the CSMN axis), averaged over 43 donors, in non-CSMN (blue) and CSMN (pink) nuclei. **b**, CSMN-specific shift (CSMN − non-CSMN) of each program (diamond) against the 30 marker-filtered random gene sets closest in CSMN coverage (grey dots); vertical line, mean of the matched random sets.

**Extended Data Fig. 4.**
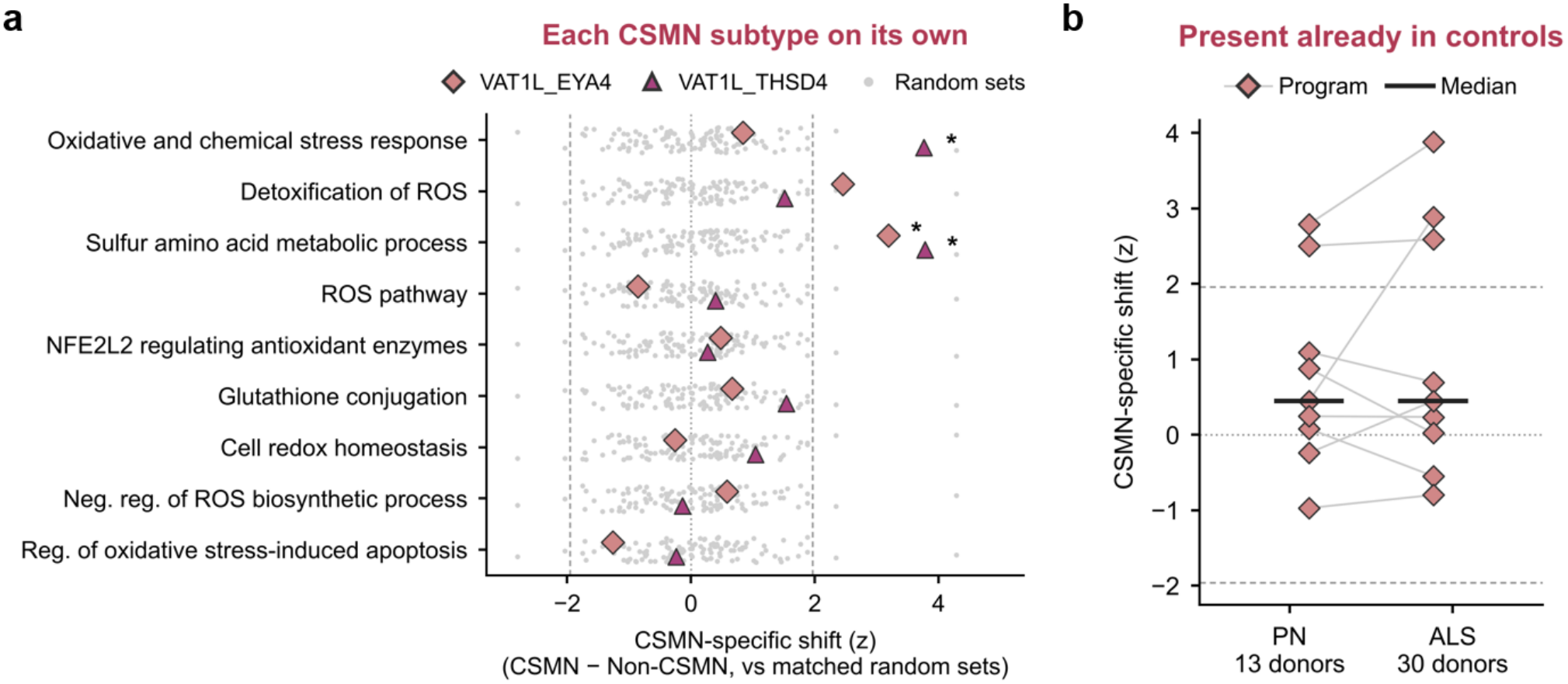
The dependence replicates in both CSMN subtypes and is already present in control cortex. **a**, CSMN-specific shift z of the nine programs computed separately for VAT1L_EYA4 (43 donors) and VAT1L_THSD4 (40 donors) CSMN, each against all non-CSMN of the same donor. z uses the same coverage model and marker-filtered random null as Fig. 1; grey dots, random gene sets; dashed lines, z = ±1.96; *BH FDR < 0.05 across the nine programs. **b**, The same z computed separately in PN (13 donors) and ALS (30 donors). Each diamond is one program and lines join the same program; horizontal bar, median. Sulfur amino acid metabolism and the oxidative and chemical stress response exceed z = 1.96 already in PN, whereas detoxification of ROS rises mainly in ALS.

**Extended Data Fig. 5.**
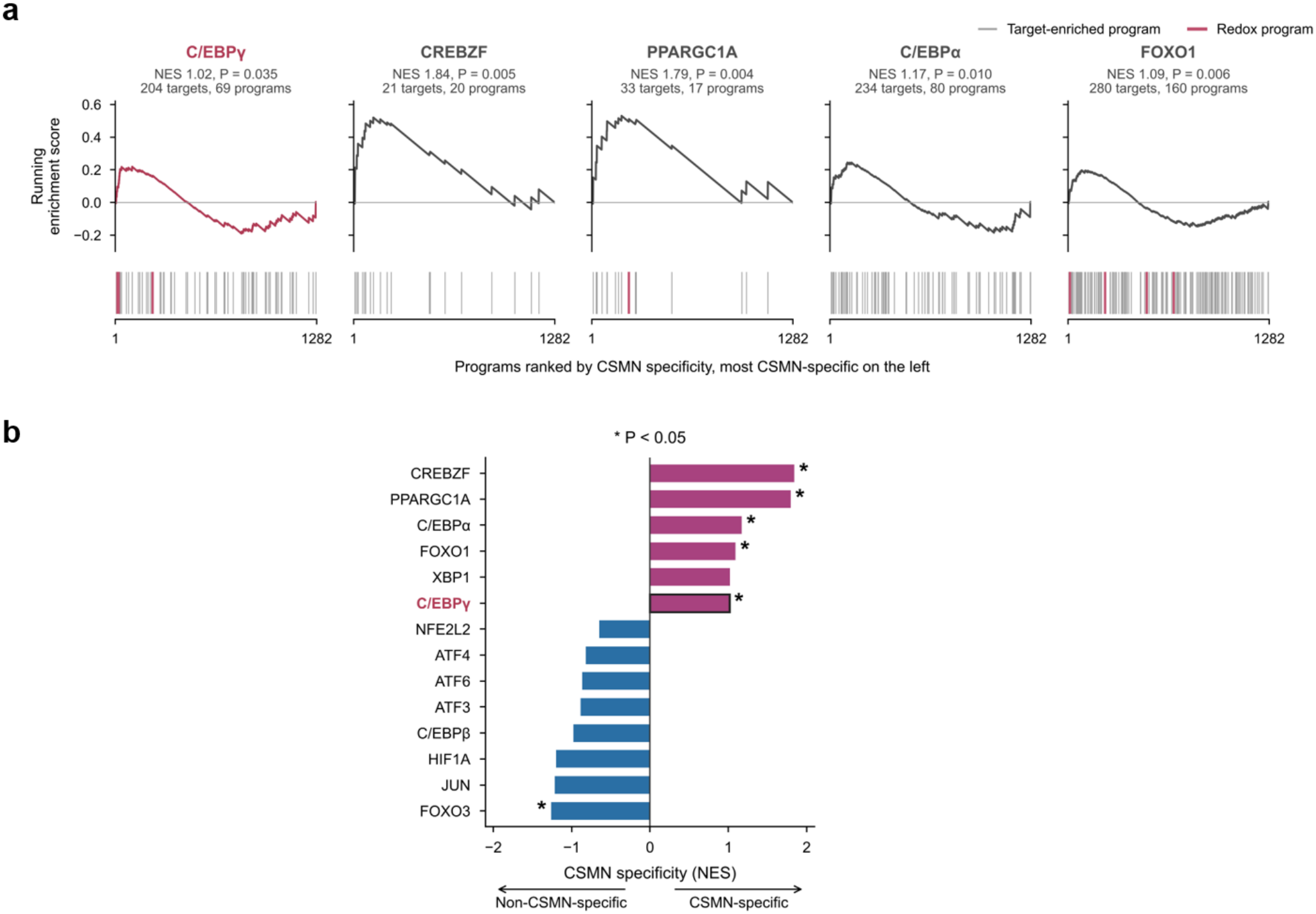
Selection of C/EBPγ among CSMN-biased stress-response transcription factors. **a**, Running enrichment along the ranking of 1,282 programs by CSMN specificity for the five stress-response factors with positive CSMN-specificity NES at nominal P < 0.05. Barcode, programs enriched for the factor’s targets; rose, redox and lipid peroxidation programs (keyword set of Fig. 1c). Above each panel, NES, permutation P, number of CollecTRI targets in the 19,341-gene universe and number of target-enriched programs. CREBZF and PPARGC1A reach the highest NES from 20 and 17 programs, whereas the leading edge of C/EBPγ is formed by the oxidative and chemical stress response and detoxification of ROS programs. **b**, CSMN-specificity NES of the 14 stress-response factors that are significant along the CSMN dependence ranking (Fig. 1d; FDR < 0.05). Magenta, CSMN-specific; blue, non-CSMN-specific; * nominal *p* < 0.05 (1,000 permutations); FDR values in Supplementary Table 3. Outlined, C/EBPγ (*p* = 0.035, FDR = 0.093).

**Extended Data Fig. 6.**
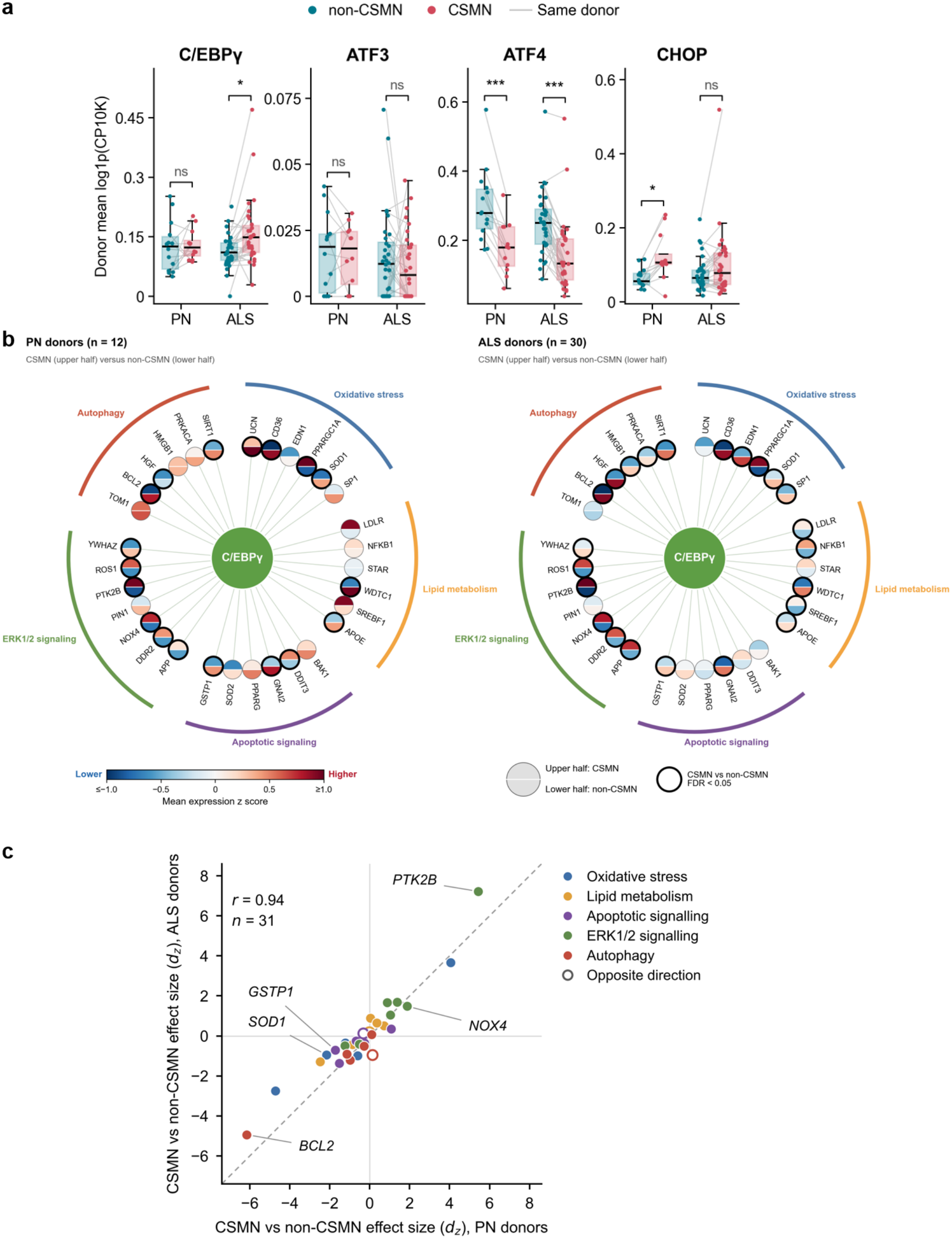
Integrated stress response transcription factors and C/EBPγ targets in CSMN and non-CSMN of PN and ALS donors. **a**, Donor mean expression (log1p CP10K) of CEBPG, ATF3, ATF4 and DDIT3 in non-CSMN and CSMN; grey lines join the two cell classes of the same donor. Brackets, CSMN versus non-CSMN within donors by two-sided paired t test with BH adjustment; *q < 0.05, ***q < 0.001; ns, not significant. **b**, C/EBPγ targets as in Fig. 1g, shown separately for PN (n = 12) and ALS (n = 30) donors; upper half of each circle, CSMN; lower half, non-CSMN; colour, mean expression z score; bold outline, CSMN versus non-CSMN FDR < 0.05. **c**, C/EBPγ target effect sizes correspond closely in PN and ALS donors. Each point is one of the 31 targets of Fig. 1g, plotted by its CSMN versus non-CSMN effect size (Cohen’s dz, within-donor paired comparison) in PN (n = 12) against ALS donors (n = 30). Colour, functional module as in Fig. 1g; open symbols, the three targets with opposite directions in the two groups (|dz| ≤ 0.95). Dashed line, y = x. Pearson r across all 31 targets.

**Extended Data Fig. 7.**
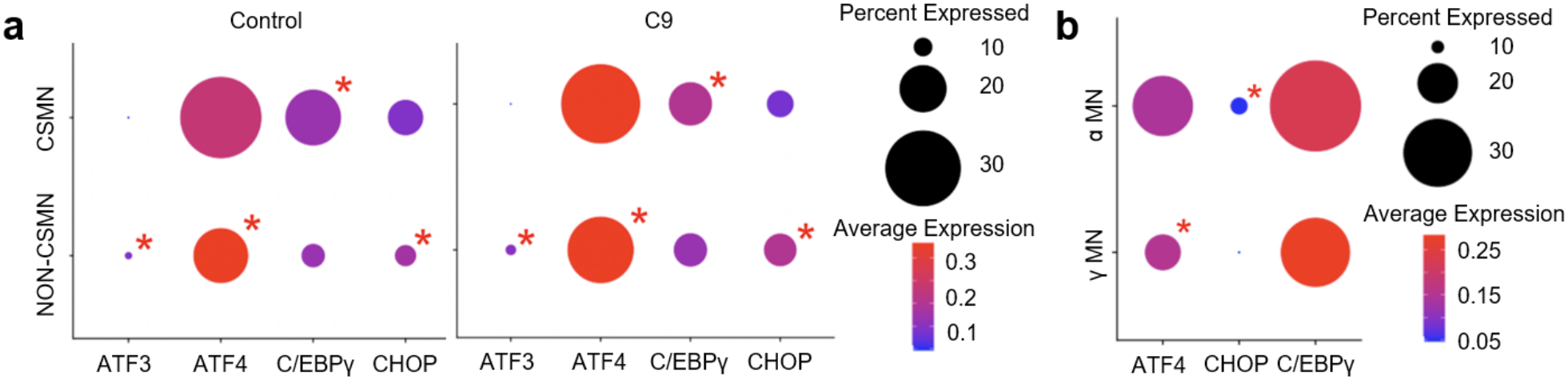
Integrated stress response transcription factors in vulnerable and resistant motor neurons. **a**, Expression of ATF3, ATF4, C/EBPγ and CHOP in CSMN and non-CSMN of adult human motor cortex from control and C9-ALS donors (GSE219280). Values are donor mean expression. **b**, Expression of ATF4, CHOP and C/EBPγ in α and γ motor neurons of intact adult mouse spinal cord (GSE161621). Dot size, percentage of nuclei expressing the gene; colour, mean expression, scaled separately for each panel. *P < 0.05 by Wilcoxon rank-sum test, placed on the cell class with the higher expression. CSMN, corticospinal motor neuron.

**Extended Data Fig. 8.**
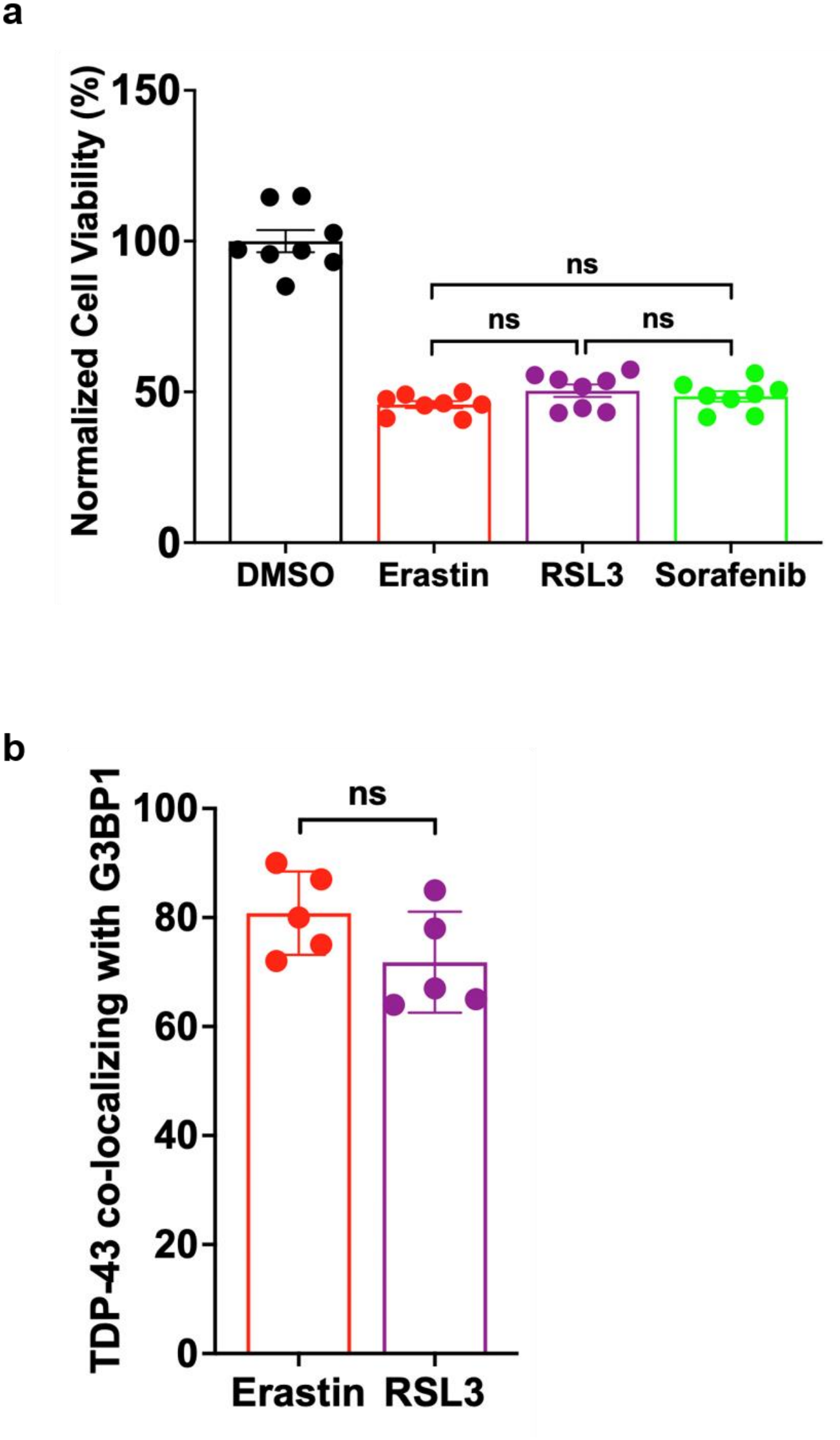
Cell viability assay in HEK293T cells exposed to ferroptosis inducers. **a,** HEK293T cells were treated with DMSO, Erastin (5 µM), RSL3 (50 nM), or Sorafenib (5 µM) for 48 hours, and normalized cell viability was assessed. Data are presented as mean ± SEM from biological replicates (n = 8). ns = not significant. Treatment with Erastin, RSL3, or Sorafenib significantly reduced cell viability compared to the DMSO control. However, no statistically significant differences were observed among the Erastin-, RSL3-, and Sorafenib-treated groups, as determined by one-way ANOVA followed by multiple comparison testing. The concentrations were chosen to achieve a comparable level of reduced cell viability. **b,** Quantification of percentage of TDP-43 granules localizing with G3BP1 granules. No statistically significant difference was observed among the drug groups that display TDP-43 pathology. Data are presented as mean ± SEM from biological replicates (n = 5). ns = not significant.

**Extended Data Fig. 9.**
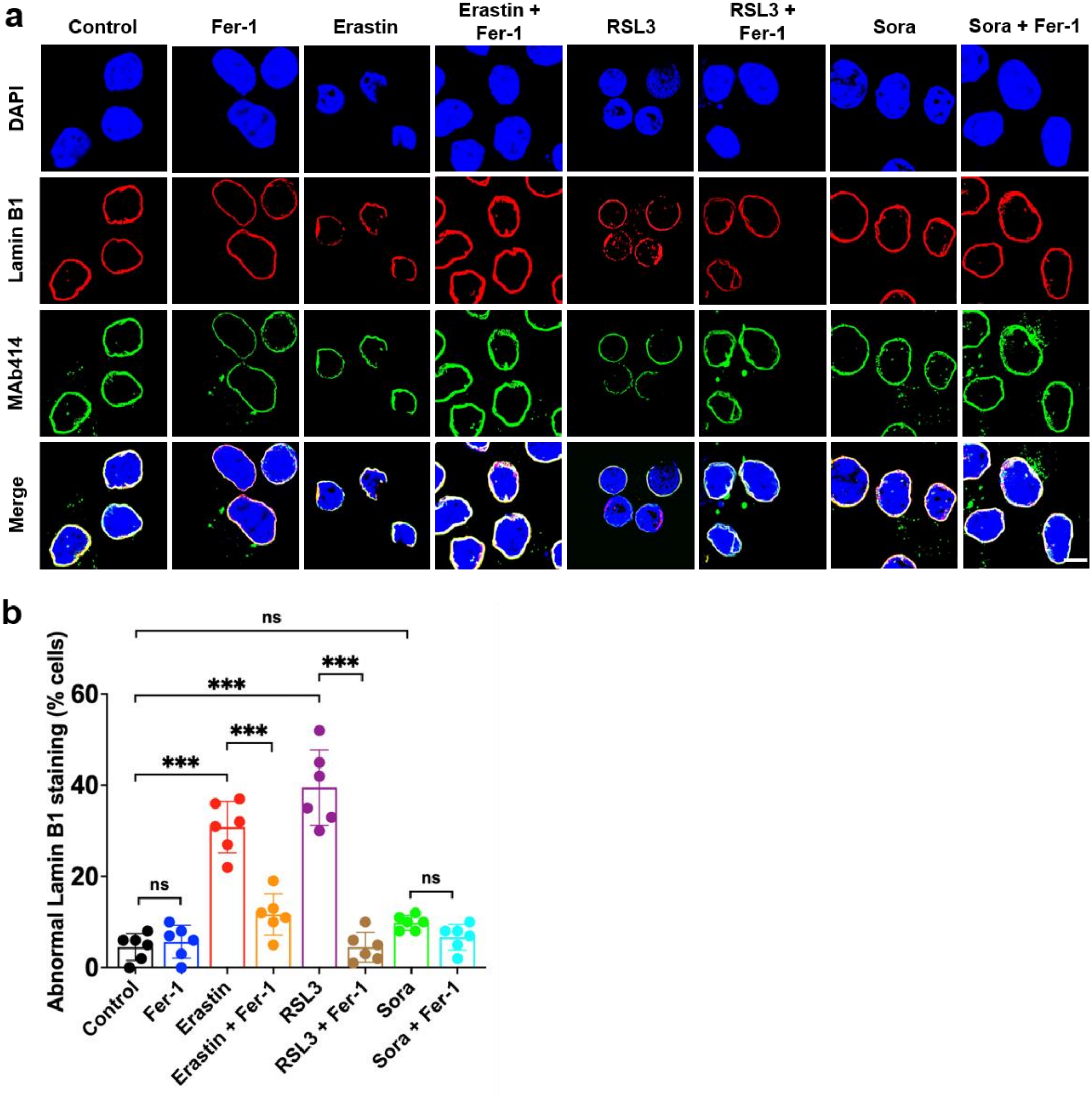
Ferroptosis induces nuclear envelope abnormalities marked by Lamin B1 disruption. **a,** Representative immunofluorescence images showing nuclear morphology (DAPI, blue), Lamin B1 (red), and nuclear pore complex protein MAb414 (green) in cells treated with Control, Fer-1 (ferrostatin-1), Erastin, Erastin + Fer-1, RSL3, RSL3 + Fer-1, Sora (sorafenib), or Sora + Fer-1. Disruption of Lamin B1 staining, characterized by irregular or discontinuous nuclear rim localization, was observed following treatment with either erastin or RSL3 and was partially rescued by Fer-1 co-treatment. Scale bar: 5 μm. **b,** Quantification of the percentage of cells showing abnormal Lamin B1 staining across treatment conditions. Biological replicates n = 6; bars represent mean ± SEM. Statistical significance was determined using appropriate tests (e.g., one-way ANOVA with post hoc comparisons); \*\*\**p* < 0.001, ns = not significant.

**Extended Data Fig. 10.**
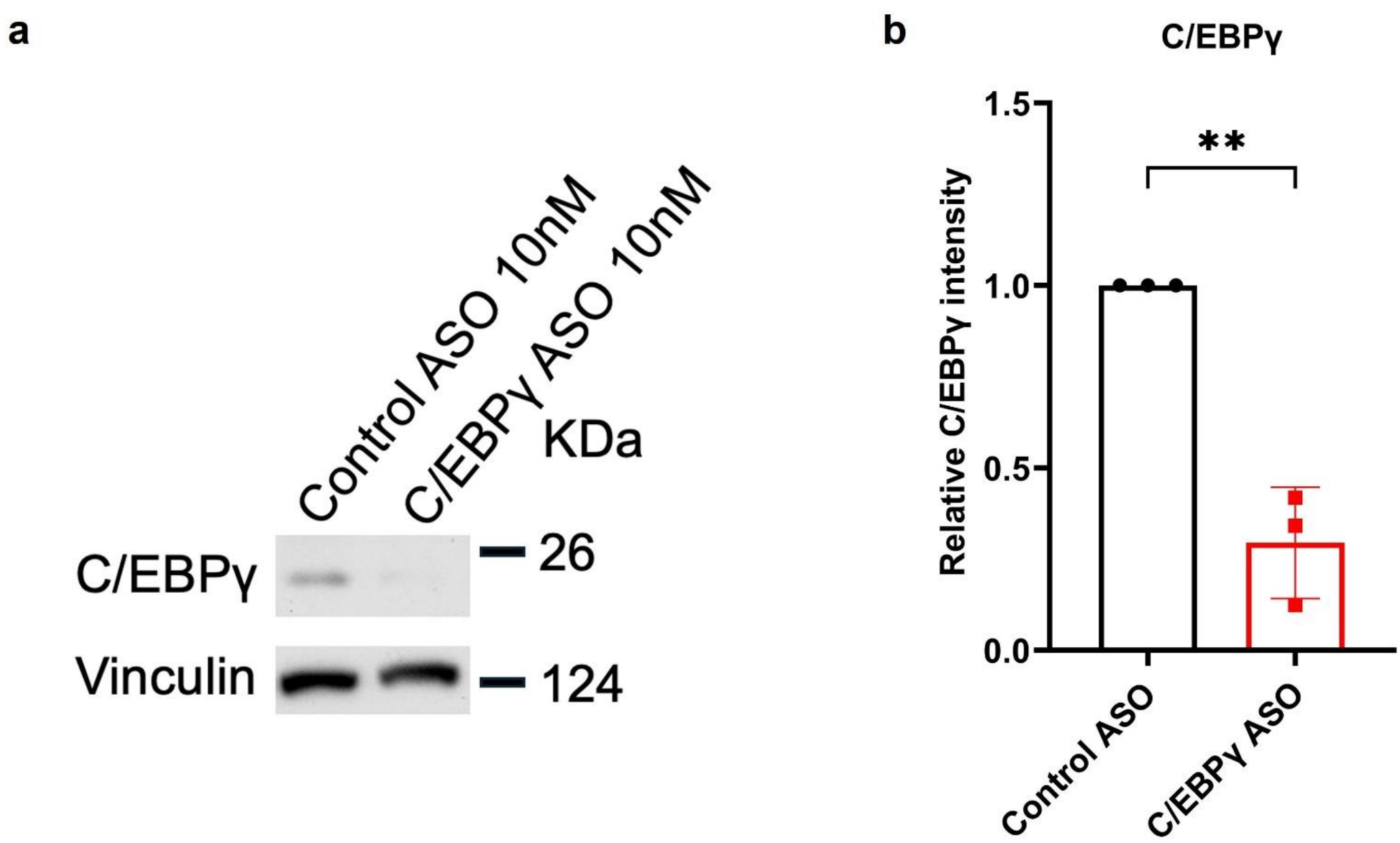
C/EBPγ protein knockdown by ASO in HEK293T cells. **a,** Western blot showing C/EBPγ expression in HEK293T cells treated with either control ASO (10 nM) or C/EBPγ ASO (10 nM) for 24 hours. **b,** Quantification of relative C/EBPγ after ASO treatment. C/EBPγ protein levels were markedly reduced in the C/EBPγ ASO-treated group compared to the control. Vinculin was used as a loading control. Molecular weights (in kDa) are indicated on the right.

**Extended Data Fig. 11.**
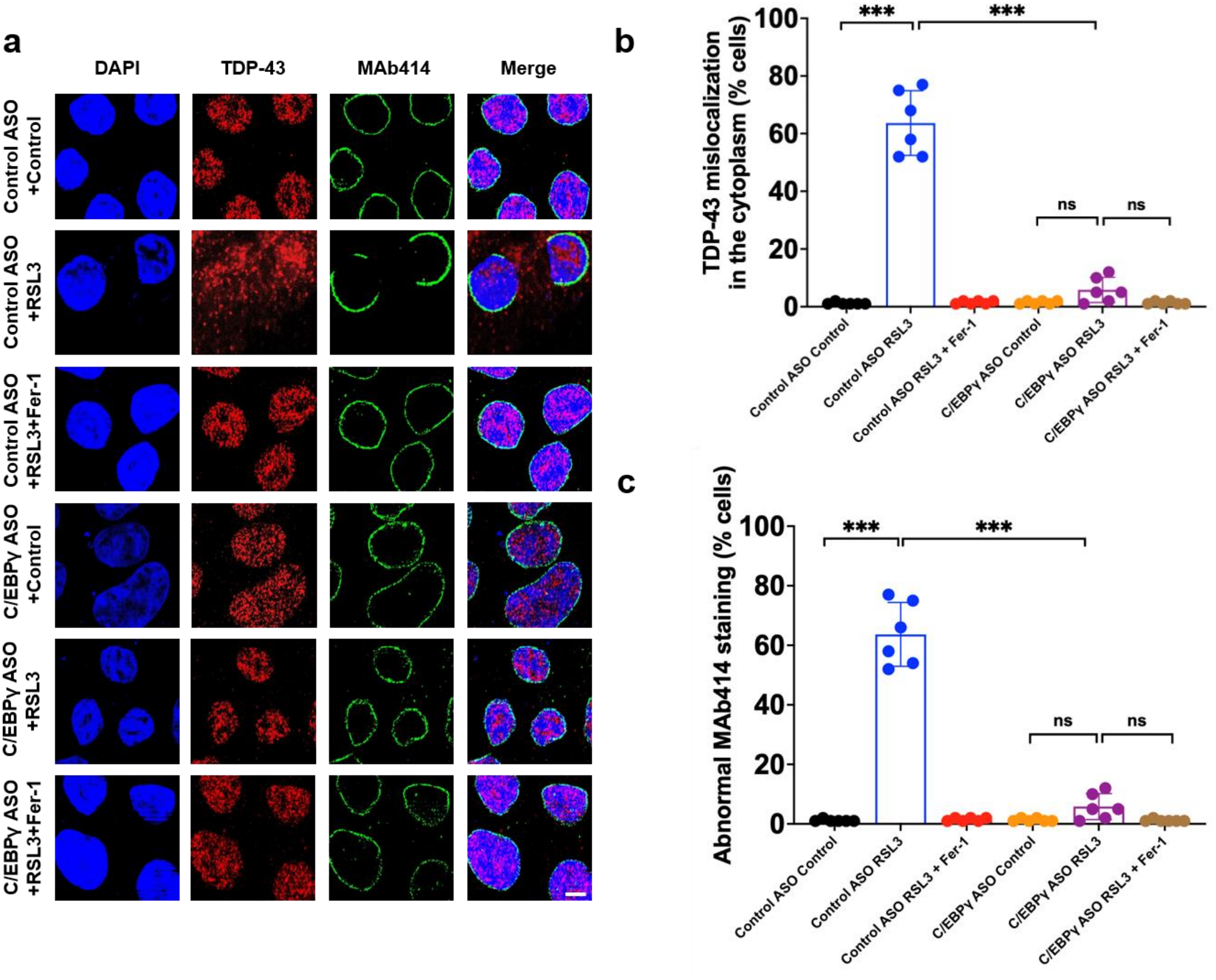
C/EBPγ ASO attenuates RSL3-induced TDP-43 mislocalization and nuclear pore abnormalities. **a,** Representative immunofluorescence images showing nuclear morphology (DAPI, blue), TDP-43(red), and nuclear pore complex protein MAb414 (green) in HEK293T cells under the treatment of RSL3 as the ferroptosis-inducing drug and 20 nM C/EBPγ ASO, which shows a rescuing effect on ferroptosis. Scale bar: 5 μm. **b,** Quantification of the percentage of TDP-43 mislocalization in the cytoplasm across ASO treatment conditions with RSL3 as ferroptosis-inducing drug. Statistical significance was determined using two-way ANOVA with post hoc comparisons. Biological replicates n = 6; bars represent mean ± SEM. \*\*\**p* < 0.001. **c,** Quantification of the percentage of cells showing abnormal MAb414 staining across ASO treatment conditions with RSL3 as ferroptosis-inducing drug. Biological replicates n = 6; bars represent mean ± SEM. Statistical significance was determined using two-way ANOVA with post hoc comparisons; \*\*\**p* < 0.001, ns = not significant.

**Extended Data Fig. 12.**
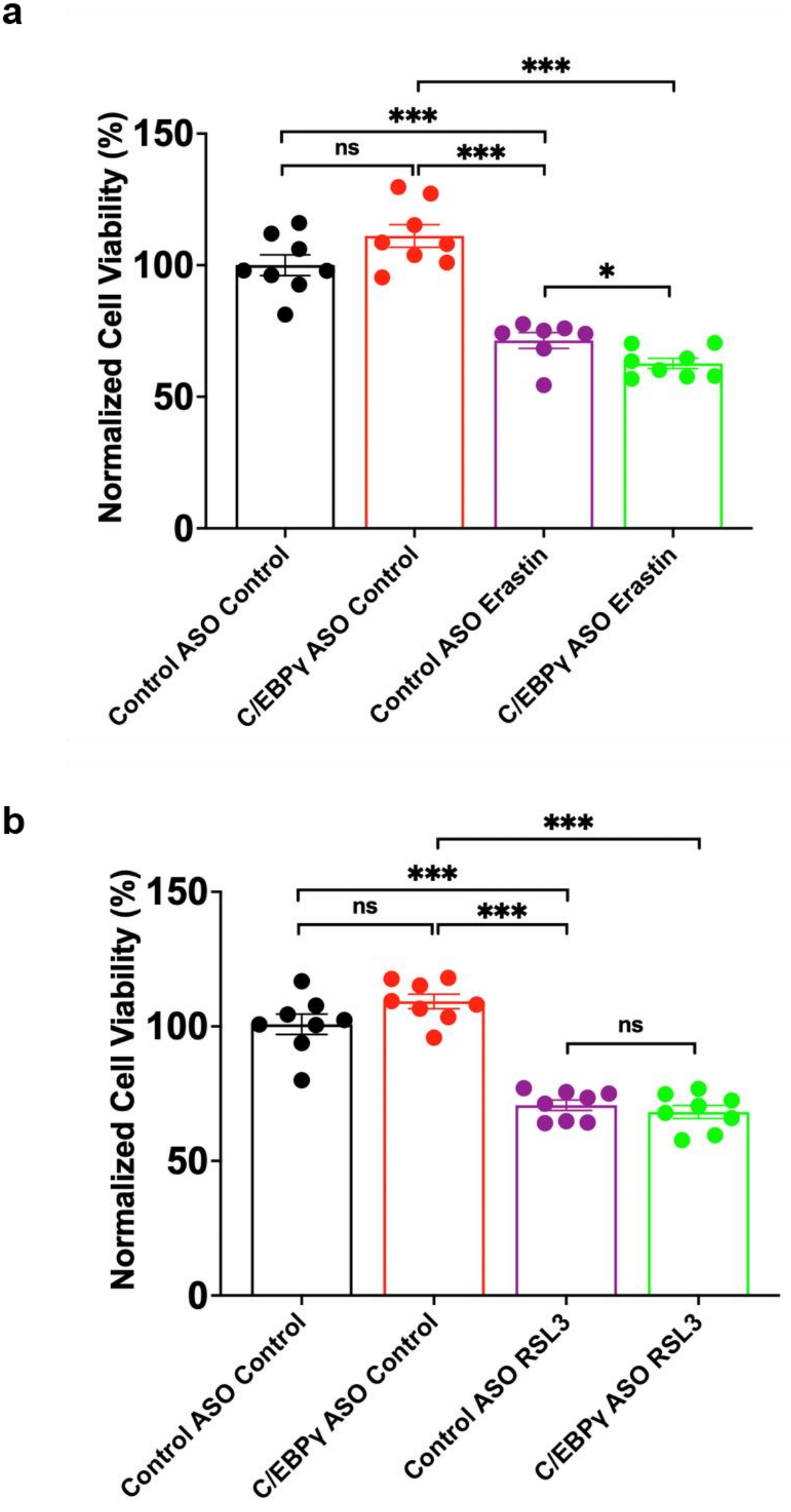
Cell viability assay in HEK293T cells exposed to ferroptosis inducers and C/EBPγ ASO. (a,b) HEK293T cells were treated with Control or C/EBPγ ASO (10 nM) for 12 h, then DMSO, Erastin (5 µM), or RSL3 (50 nM) for 48 hours, and normalized cell viability was assessed. Data are presented as mean ± SEM from biological replicates (n = 7–8). ***p < 0.001, *p < 0.05, ns = not significant. Statistical significance determined by two-way ANOVA followed by multiple comparison testing. The concentrations were chosen to achieve a comparable level of reduced cell viability.

**Extended Data Fig. 13.**
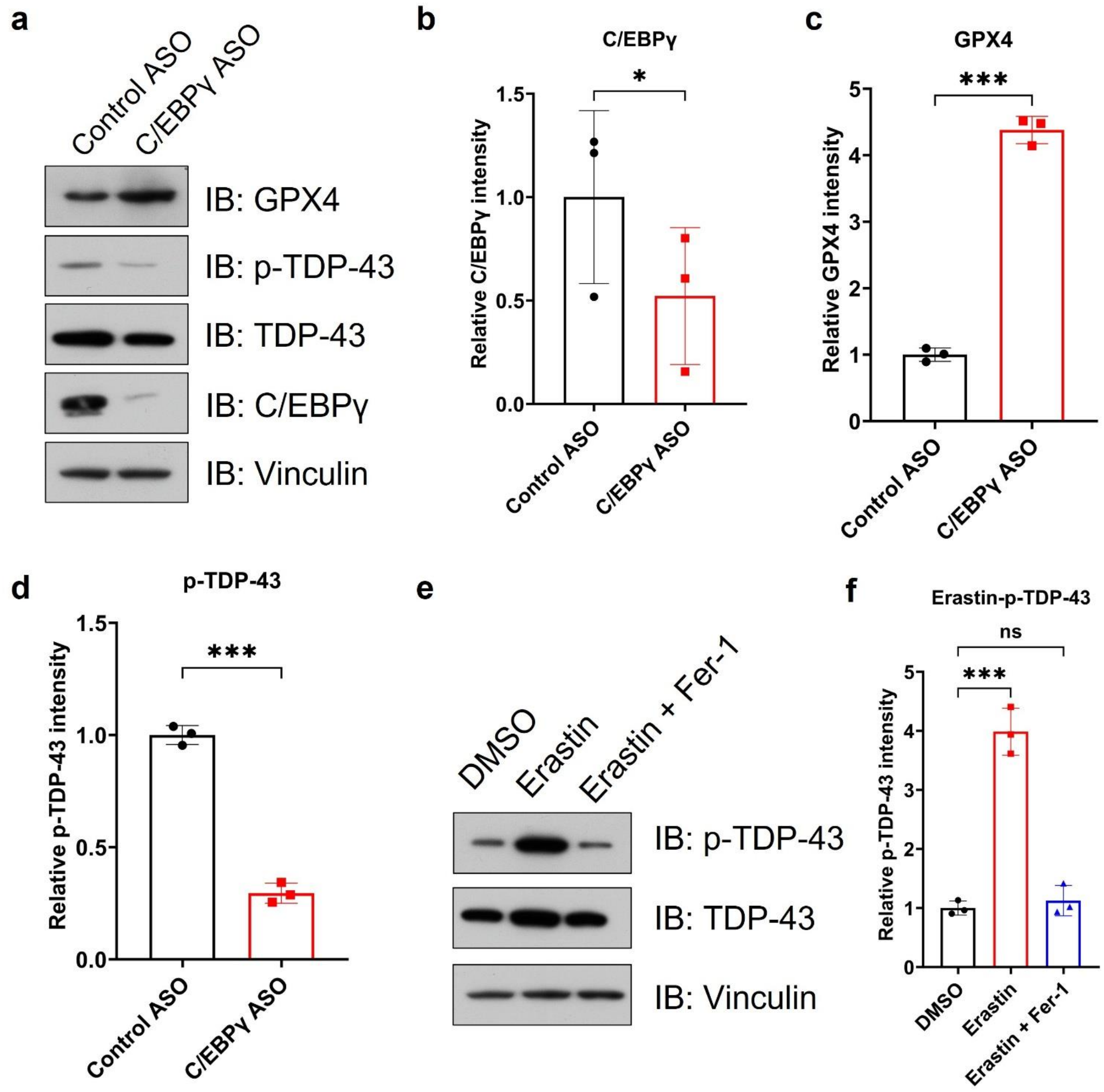
GPX4 abundance and TDP-43 phosphorylation following C/EBPγ-targeting ASO or erastin treatment in iPSC-derived motor neurons. **a,** Representative immunoblots of GPX4, phosphorylated TDP-43 (p-TDP-43), total TDP-43, C/EBPγ and vinculin in induced pluripotent stem cell (iPSC)-derived motor neurons treated with control ASO or C/EBPγ-targeting ASO. **b-d,** Quantification of relative C/EBPγ (b), GPX4 (c) and p-TDP-43 (d) band intensities following the treatments shown in a. **e,** Representative immunoblots from iPSC-derived motor neurons treated with DMSO, erastin or erastin plus ferrostatin-1 (Fer-1). **f,** Quantification of relative p-TDP-43 band intensity under the conditions shown in e. Three independent cultures are plotted per group. Brackets indicate the comparisons evaluated; ns, not significant. ASO, antisense oligonucleotide.

